# Using eco-geomorphological signatures for fine-scale probabilistic mapping: automated classification of Annex I coastal dune habitats across the Atlantic biogeographic region

**DOI:** 10.64898/2026.12.23.775749

**Authors:** Orane Mordacq, Bruno Castelle, Vincent Marieu, Malia Scoville, Maxime Dahirel, Dries Bonte

**Affiliations:** Univ. Bordeaux, CNRS, Bordeaux INP, EPOC UMR 5805, Allée Geoffroy Sainte-Hilare, Pessac, 33600, France; Department of Biology, Terrestrial ecology unit, Ghent University, K.L. Ledeganckstraat 35, B-9000, Ghent, Belgium; Univ. Rennes, CNRS, ECOBIO (Ecosystèmes, biodiversité, évolution)—UMR 6553, 263 avenue du Général Leclerc, F-35000, Rennes, France; Department of Plant Ecology, Technische Universität Berlin, Institute of Ecology, Rothenburgstr. 12, 12165, Berlin, Germany

**Keywords:** coastal dune, habitat classification, Random Forest, biogeomorphology, neighbourhood metrics

## Abstract

Coastal dune habitats are highly dynamic and exhibit fine-scale heterogeneity, complicating the large-scale monitoring needed for conservation status assessment. Here, we introduce a probabilistic classification model with a 20-cm resolution for mapping coastal dune habitats of European conservation interest under the Habitats Directive (92/43/EEC) across the Atlantic biogeographic region. We target embryonic dunes, white dunes, and grey dunes, which support coastal biodiversity, while foredune habitats additionally contribute to coastal protection through sand capture and dune formation. The model assumes that foredune geomorphology is shaped by active or past biogeomorphological feedbacks associated with dominant dune-engineer species. To capture these signatures, we derived up to 410 variables from publicly available RGB imagery and elevation data (652 where near-infrared (NIR) imagery was available), including texture metrics, geomorphometric descriptors, directional and non-directional spatial indices. Using data from 38 sites across eight countries, we developed a reproducible Random Forest workflow and evaluated model performance using spatially separated folds for cross-validation. Based on 42 selected predictors (50 when including NIR), the model achieved an overall accuracy of *≈* 0.70, with particularly strong performance for white dunes (F1-score *≈* 0.70). Detection of embryonic and grey dunes improved when geomorphological and neighbourhood features were included. NIR predictors provided modest gains but were limited by data availability. Our results demonstrate that integrating spectral, spatial, and geomorphological signatures improves dune habitat classification at the biogeographic scale. The resulting probability maps enable consistent large-scale monitoring of dynamic dune habitats and provide a robust basis for evaluating conservation status.

**Graphical Abstract:** 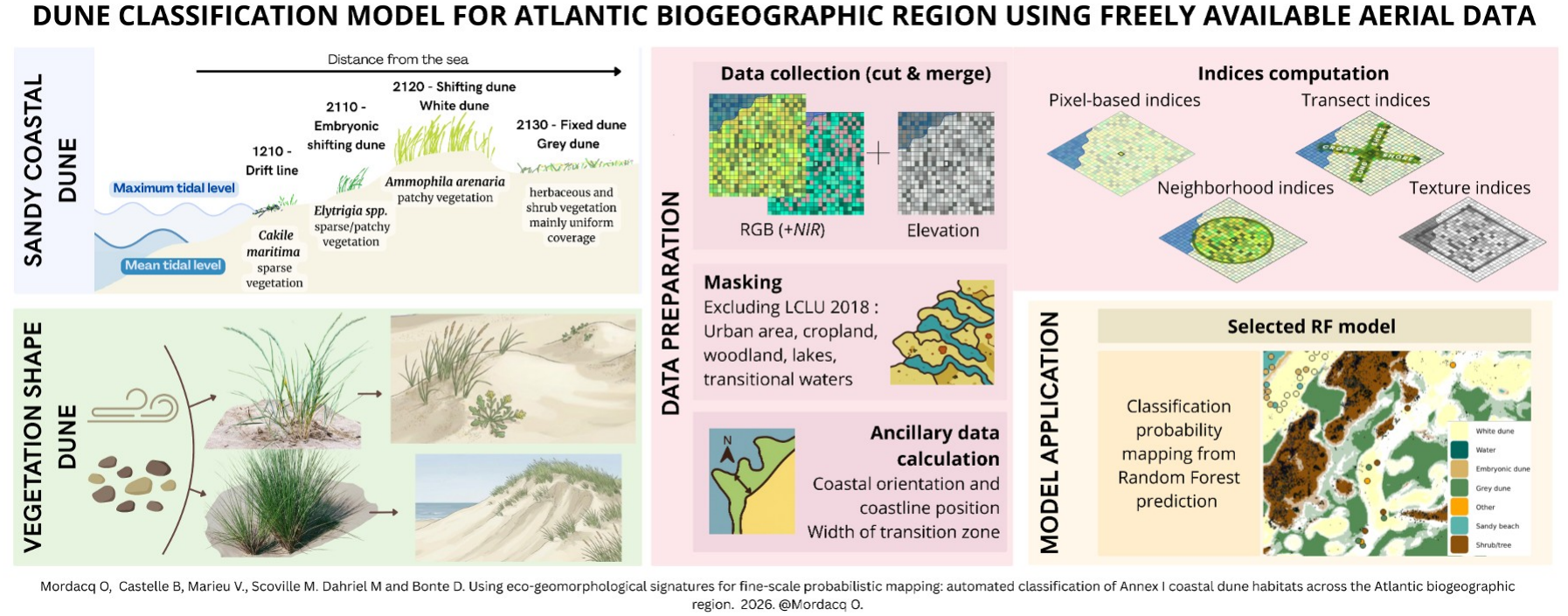

**Highlights:**

- Transferable workflow for probabilistic mapping of dune habitats at 20-cm resolution
- Random Forest model validated across 38 sites in eight countries
- Freely available data enable biogeographic-scale for EU dune habitat monitoring
- Overall classification accuracy reached 70% across Atlantic biogeographic region
- Spectral and geomorphological signatures enhanced habitat classification

## 1. Introduction

Sandy coastal dunes are habitats of community interest listed in Annex I of the Habitats Directive (92/43/EEC; hereafter Annex I HD). They are recognized for their high conservation value and specialized biodiversity (Maun, 2009; European Commission, 2013; Everard et al., 2010), as well as for their sensitivity to environmental change and human pressures, and their role in coastal protection (Arkema et al., 2013; van Puijenbroek et al., 2017; Barbier et al., 2008). Among foredune habitats, Annex I HD includes habitat 2110 – Embryonic shifting dunes and 2120 – Shifting dunes with *Ammophila arenaria* (’white dunes’). The transitional dune habitat 2130, Fixed coastal dunes with herbaceous vegetation (’grey dunes’), is a priority habitat with significant floristic diversity (European Commission, 2013) (Figure 1A). Under Article 17 of the Habitat Directive, European Union member states are required to report every six years on the distribution, structure, function and trends to support conservation of habitats of community interest. Although Annex I HD provides standardized habitat definitions and species-based diagnostic criteria, implementing uniform, scalable and reproducible approaches to map habitat distribution remains challenging (Delbosc et al., 2021; Daniel Kissling et al., 2024). Coastal dune habitats are typically monitored through detailed field surveys, visual interpretation of aerial photograph and, increasingly, citizen science initiatives (Rossetti et al., 2026; Xie et al., 2008). While these approaches provide accurate local assessments, they are labour-intensive (Schmidt et al., 2004), difficult to scale across regions, and poorly suited to tracking the rapid dynamics of dune systems (Walker et al., 2017; Chelli et al., 2022; Moore et al., 2025).

**Figure 1:**
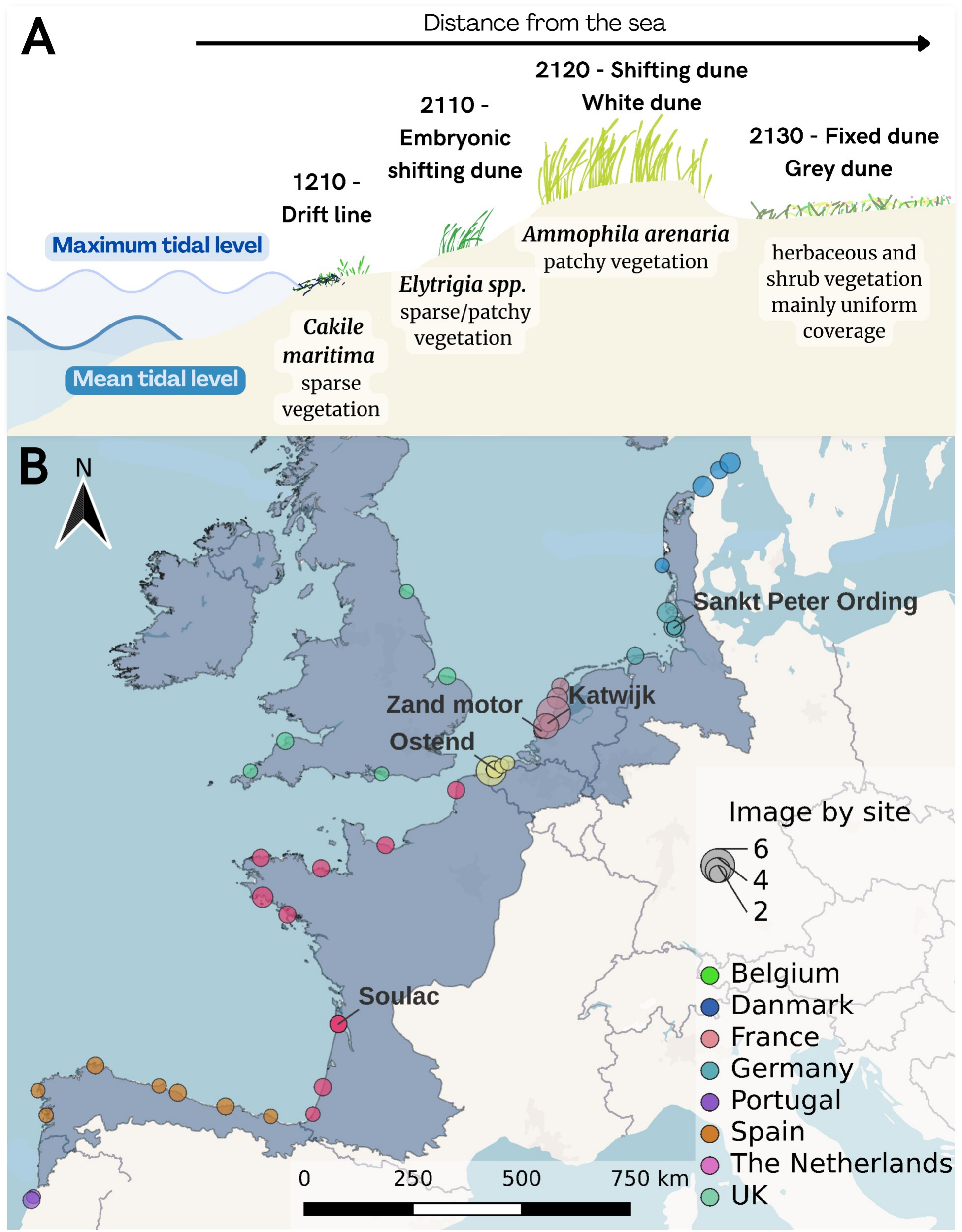
(A) Illustration of selected target habitat types listed in Annex I HD and their characteristic species. (B) Locations used for habitat labelling. Field-based ground-truth sites are labelled; additional sites were used for image-based labelling (see 2.5). The blue polygon delineates the Atlantic biogeographic region Cervellini et al. (2020). Some sites in Denmark and Portugal were located slightly outside the Atlantic biogeographic region stricto sensu, but in areas with comparable floristic composition (Marcenò et al., 2018). Drone data were collected at Sankt Peter-Ording (GE). Background: OpenStreetMap (ODbL).

This challenge is particularly pronounced for embryonic and white dunes, which are highly spatially heterogeneous and can shift rapidly through space and time (Walker et al., 2017; Chelli et al., 2022; Moore et al., 2025). What remains stable, however, is the dune-building processes. Biogeomorphological feedbacks, between a limited set of dominant dune-building species and aeolian processes, shape characteristic and persistent signatures in the landscape (Bonte et al., 2021; Moore et al., 2025). These species influence local sediment dynamics by reducing airflow velocities within and downwind of plants. This affects plant abundance, spacing, cover and species composition, which in turn shape local geomorphology by promoting sand deposition, dune growth and vertical accretion (Moore et al., 2025; Hesp, 1989; Maun, 2009; Bonte et al., 2021; Riffe et al., 2026). By acting as ecological engineers, these plants induce persistent modifications in the physical form of their environment, in this case dune ridges, fringe, ripples, cordons and characteristic patterns of surface roughness, a process referred to as biomorphogenesis.

In the Atlantic biogeographical region (Figure 1B), foredune dynamics are primarily shaped by two dominant ecosystem-engineering species (Marcenò et al., 2018). The European marram grass *Ammophila arenaria* is a key dune engineering species that dominates white dunes. Its growth and performance both depend on, and actively modify, aeolian sand fluxes, ultimately shaping dune morphology and promoting the development of high and steep foredunes (van Puijenbroek et al., 2017; Hesp, 2002; Lammers et al., 2024b). By contrast, *Elytrigia juncea* tends to establish more sparsely, producing lower and more diffuse dune forms (Lammers et al., 2024a). A third species, *Leymus arenarius*, commonly found in the white dunes in the northern part of the biogeographical region, contributes to the formation of nebkha dunes. The effect of these engineers extends beyond the stage at which they are dominant. The landforms they build are part of their extended phenotype, and persist as sand supply and sediment dynamics decline landward. In grey dunes, this inherited structure provides the foundation on which other plants, mosses and lichens establish. Grey dunes can therefore be viewed as carrying the end stage of the engineers’ extended phenotype: a signature created in a dynamic system and retained in a more stable one. We thus expect all three habitats to be identifiable from eco-geomorphological signatures, reflecting active engineering in embryonic and white dunes and its legacy in grey dunes (Albertson et al., 2022). Under the Habitats directive, the contrasting dune morphologies are relevant to the habitat distinctions (European Commission, 2013) and geomorphological properties partially emerge from feedback mechanisms between biotic and abiotic processes.

These biogeomorphological signatures provide an opportunity to monitor habitats by combining optical and topographic information. Remote sensing technology, through aircraft-based imagery and topographic data, is particularly suited to this purpose because it enables frequent, high-resolution observations over large areas (Daniel Kissling et al., 2024). Existing coastal habitat-mapping studies often remain difficult to transfer across regions, because models are commonly developed, trained and evaluated within individual sites or relatively restricted geographical areas e. g. Agrillo et al. (2023); Pafumi et al. (2025). In dune ecosystems, many studies rely on very high-resolution imagery acquired by unmanned aerial vehicles (UAV) (Laporte-Fauret et al., 2020; Cruz et al., 2023; Suo et al., 2019). Although UAV imagery can provide an effective link between field observations and satellite-based remote sensing, its limited spatial coverage constrains its applicability to large-scale and geographically transferable habitat classification. Conversely, satellite imagery in coastal ecosystem, such as Agrillo et al. (2023); Marzialetti et al. (2019); Martín-Gallego et al. (2025); Brownett and Mills (2017), provides the spatial extent required for regional to global assessments, but may lack the spatial resolution needed to distinguish fine-scale habitat features. High-resolution, nationwide aerial imagery, such as that used by Timm and McGarigal (2012); Ryan et al. (2025), may therefore offer a useful compromise between spatial resolution and spatial coverage. This balance could provide a more appropriate basis to develop a habitat-classification model across dune systems at broader spatial scales.

The recent increasing availability of freely accessible high resolution (sub-meter) elevation data and spectral imagery in Europe, including national orthophotographs and coastal LiDAR or photogrammetry-derived Digital Terrain Models (DTM) provides therefore new opportunities for large-scale monitoring of vegetation dynamics and habitat development. These datasets enable the extraction of geomorphological features (e.g. dune elevation, slope), spectral proxies (e.g. vegetation indices) and textures features (e.g. roughness). Such variables can capture aspects of the biogeomorphological influence of dune-building engineer species, and could thus improve the performance of coastal dune habitat classification at biogeographic scales (Agrillo et al., 2023; Schenone et al., 2025). The use of spectral zone statistics may therefore reflect both physical habitat structure and vegetation characteristics, including cover, spatial aggregation, and contagion. In this context, machine-learning approaches provide a suitable framework for integrating these heterogeneous environmental variables. More than two decades ago, Sluiter (2005) demonstrated the potential of Random Forest (Breiman, 2001), a supervised machine-learning algorithm, for vegetation classification. Since then, Random Forest has been widely applied in coastal ecosystems for vegetation classification (Sluiter, 2005; Marzialetti et al., 2019; Laporte-Fauret et al., 2020), land-cover mapping (Timm and McGarigal, 2012), and habitat classification (Pafumi et al., 2025; Agrillo et al., 2023; Cruz et al., 2023). The near-infrared (NIR) band commonly used in vegetation-related applications (Croft et al., 2014; Xie et al., 2008) is not consistently available across existing European datasets, whereas RGB (Red, Green, Blue) imagery is widely accessible. An RGB-based approach could therefore provide broader applicability, although potentially at the cost of reduced model performance.

Here, we develop a reproducible workflow for fine-scale mapping of Annex I HD coastal foredune habitats across the Atlantic biogeographical region at a spatial resolution of 0.20 m. The workflow combines widely available spectral imagery and elevation data with standardized preprocessing, predictor extraction, and supervised machine-learning models. Specifically, we integrate pixel-based variables with non-directional (zonal) and directional neighbourhood indices calculated in the cross- and long-shore direction. Our approach reframes habitat detection around detecting the spatial context and the expected biogeomorphological feedbacks of dune-building engineers, rather than relying solely on sparse or discontinuous pixel-based vegetation cover. Elements of this approach have previously been explored in coastal dune mapping using geomorphological indices (Groom et al., 2015; Agrillo et al., 2023; Cruz et al., 2023; Patton et al., 2019), neighbourhood metrics (Timm and McGarigal, 2012), and geomorphological and spectral zonal statistics (Agrillo et al., 2023). However, these elements have not been combined and integrated under the assumption of linking vegetation driven processes to landscape scale spatial patterns. Specifically, we aim to: (1) assess the importance of spectral, elevation, geomorphological and textural variables in coastal dune habitats detection; (2) evaluate the added value of collecting near-infrared band; and (3) identify, validate, and provide the best-performing model for operational coastal dune habitat mapping.

## 2. Materials and Methods

Figure 2 illustrates the methodological workflow adopted in this study, which comprises two main phases: (1) data collection and preparation, including the acquisition of predictor variables and habitat labels; and (2) machine-learning model development and evaluation, encompassing variable selection, model training, testing, and validation. The following sections describe the study area, the remote sensing and ancillary datasets used to derive the predictor variables, as well as the habitat labelling approach based on image interpretation and field surveys. A dedicated section presents the derivation of the predictor indices. Finally, the model development framework is detailed, including the training and testing procedures based on image-derived labels, the variable selection strategy, and the independent validation of the final models using field-derived labels.

**Figure 2:**
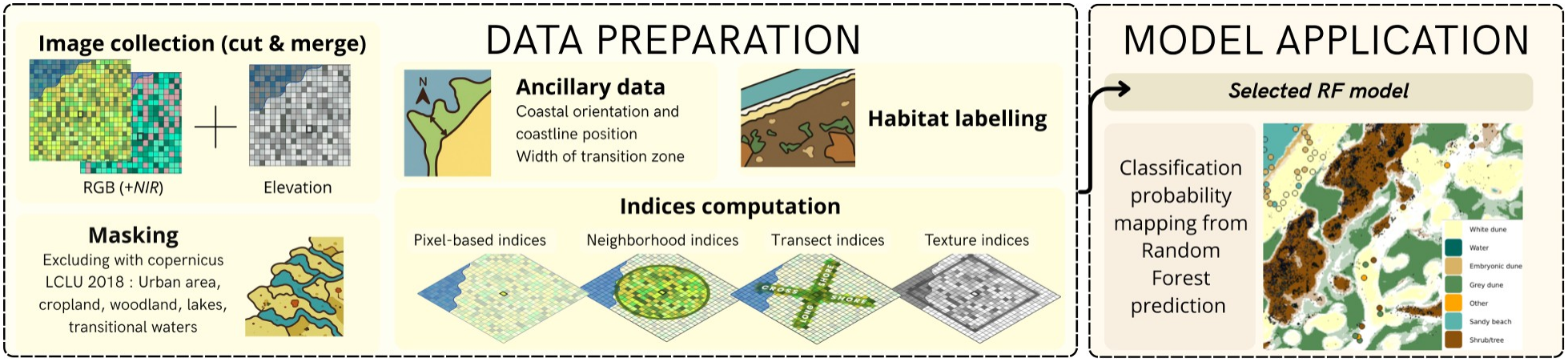
Detailed flowchart of the data preparation and model application procedure used for classifying coastal dune habitats within the Atlantic biogeographical region using remote sensing data and a Random Forest approach. *Selected Model* creation is described in Figure 3

### 2.1. Study area and target habitats

The coastline of the Atlantic biogeographical region sensu Cervellini et al. (2020) comprises approximately 3,900 km of sandy shores (Castelle and Dahirel, 2024) across nine countries. Across that region, vegetated coastal dunes typically follow a well-defined zonation pattern from sea to land: embryonic dunes to main shifting dune, and then stabilized dunes (Juel et al., 2013) (Figure 1A). This zonation corresponds to three habitats of community interest defined in the Annex I of the Habitats Directive (Appendix A): 2110 Embryonic shifting dunes, 2120 Shifting dunes along the shoreline with *Ammophila arenaria* (‘white dune’), and 2130 Fixed coastal dunes with herbaceous vegetation (‘grey dune’). Many characteristic species of embryonic and shifting dunes, including the primary dune-building grasses *Ammophila arenaria* and *Elytrigia juncea* occur across the entire coastline of the study area. In contrast, some species have more restricted distributions, such as *Leymus arenarius*, which occurs predominantly in northern areas (GBIF, 2023). Species composition in grey dunes is more variable, as reflected in the Annex I classification, which distinguished several subtypes corresponding to different geographic zones (see Appendix A and Gaudillat et al. (2018)). The drift line, although considered its own habitat in Annex I (1210), is functionally included within habitat 2110 on sandy substrates in recent interpretations (Gaudillat et al., 2018). We excluded habitat 1210 from the mapping because its identification requires late-summer imagery which was not consistently available. Its strong phenological variation and its limited and spatially restricted occurrence along the shoreline further constrain reliable classification (Cruz et al., 2023).

### 2.2. Remote Sensing Data

The primary dataset comprised aerial orthophotos and corresponding elevation layers covering 38 sites, obtained mainly from publicly available national databases (Figure 1, Appendix B). Each site contained between one and six images, resulting in a total of 86 image tiles of (250 m *×* 250 m). Sites were required to have co-located elevation and spectral data consisting of red, green, and blue (RGB) bands, with minimal temporal mismatch between datasets. Near-Infrared (NIR) data were included where available. At one site, Sankt Peter-Ording, Germany (SPO-GE), a UAV orthomosaic provided by project stakeholders was used because recent national aerial imagery was unavailable. The UAV orthomosaic underwent the same processing as the national aerial imagery, except for radiometric calibration. Relative radiometric harmonization was performed using an aerial imagery used for model training as an external reference.

Sites were selected using a stratified approach based on data availability, including the availability of a digital terrain model (DTM) and NIR data. Parts of the coasts of the Atlantic region (namely Northern Portugal, Ireland, and parts of the United Kingdom) were excluded from site selection because they did not meet the minimum requirements for co-located spectral and elevation data. Recent datasets with moderate-to-high resolution and image quality were prioritised, based on the presence of minimal artefacts, appropriate exposure, and availability of recent high-quality ground-level imagery. Natural dune systems were preferred, planted dunes on non-natural profiles (as NbS for instance (Strypsteen and De Vries, 2002)) were excluded.

This use of pre-existing data resulted in variations in spatial and temporal resolution and sensor characteristics, including camera type, wavelengths, and calibration. All images were standardized to the GeoTIFF format, with spectral layers stored as 8-bit and elevation layers as float32. All data were georeferenced and projected to the European Terrestrial Reference System 1989 (ETRS89; EPSG:3035). Spectral and elevation raster layers were stacked into a single multiband raster, using nearest-neighbour resampling to ensure spatial alignment, tiled into 250 m *×* 250 m segments, and resampled (interpolated or downsampled depending of the original resolution) to a uniform spatial resolution of 20 cm. The original spatial resolutions are reported in Appendix B. Urban areas, cropland, woodland, forests, lakes, reservoirs, and transitional waters were masked out using the Copernicus Coastal Zone 2018 product (European Environment Agency, 2021).

### 2.3. Ancillary data

Ancillary data on coastline orientation and position was based on the Shoreline Monitor (http://shorelinemonitor.deltares.nl/) dataset (Luijendijk et al., 2018), which was further post-processed in (Castelle and Dahirel, 2024; Castelle et al., 2024). The width of the beach-dune transition zone was obtained from Athanasiou et al. (2024). Coastline position was used to calculate the absolute distance of each pixel from the sea and its relative distance normalized by the width of the transition zone. This normalisation accounts for local coastal morphology, as the distance between the shoreline and the beginning of the dune system varies among sites (Maun, 2009).

### 2.4. Prediction variables : indices

#### 2.4.1. Pixel-based index

We calculated variables describing coastal dune ecosystem mosaics (Timm and McGarigal, 2012) and morphology (Malavasi et al., 2021; Agrillo et al., 2023). In total, 652 variables were derived from RGB, NIR (where available), and elevation layers for each image (details in Appendix C). We calculated spectral indices capturing soil features (e.g., Brightness Index, Colouration Index), water features (e.g., NDWI, WaterIndices), and canopy characteristics (e.g., Simple Ratio, NDVI). Using multiple spectral variables helps minimize the effects of varying soil spectra and vegetation phenology. We used R (R Core Team, 2022) to compute color-space transformations, including CIE Lab (luminance, red–green, and blue–yellow channels) and HSV (Hue, Saturation, and Value). Based on the RGB layers, we derived 13 pixel-based indices, and an additional 15 indices from the NIR layer.

#### 2.4.2. Neighbourhood and transect spectral metrics

We adopted a pixel-neighbourhood approach to characterise surrounding variation and reduce sensitivity to small intra-dune variations. For each spectral index, we calculated the mean, 5th percentile, 95th percentile, standard deviation, and coefficient of variation of each spectral index of all pixels within a 2.5-m radius around each target pixel. This radius approximately corresponds to the value of 2.3 m found by Berghuis et al. (2026) as the best scale for biogeomorphic interactions among neighbouring vegetation patches in developing coastal dune systems, thereby capturing ecologically relevant spatial structure while limiting spatial smoothing. Because coastal dune systems are strongly structured along the sea-to land gradient (Maun, 2009), we also calculated these statistics for longshore and cross-shore transects extending 2.5-meter from each focal pixel. Coastal orientation data (Castelle and Dahirel, 2024; Luijendijk et al., 2018; Castelle et al., 2024) were used to define the longshore and cross-shore axes (Figure 2). Finally, texture metrics were calculated from the RGB based on 2.5 m wide moving-window using grey level co-occurrence matrices (GLCM) implemented in the glcm package (Zvoleff, 2020).

#### 2.4.3. Geomorphological variables

From the elevation layers, we derived geomorphological predictors also based on a pixel-neighbourhood approach with 2.5-m radius around each target pixel. We calculated terrain characteristics, including slope, aspect, flow direction, roughness, and Global Moran’s I, implemented in the terra package (Hijmans et al., 2022) and planform, profile, total, Bolstad’s, and McNab’s curvature using the RichDEM package (Barnes, 2016). Texture metrics were calculated from elevation bands using n the glcm package (Zvoleff, 2020).

### 2.5. Response variables : Habitat labelling

We employed two complementary approaches for habitat labelling: image-based delineation of georeferenced vector polygons and field-based ground control points (GCPs). Image-based polygons covered larger areas and were used to train and test the supervised machine-learning model, whereas field-based GCPs provided higher positional precision but more limited spatial coverage and are used for independent validation of the model. As noted by Houser et al. (2022), larger training datasets generally improve predictive performance, while field data enhance the validity of conceptual models; thus, both approaches offer distinct value. Seven classes were assigned to the labelled polygons: embryonic dune, white dune, grey dune, sand, water, shrubs/trees, and other (e.g. cars, roads, infrastructure).

#### 2.5.1. Images-based labelling

Habitat polygons were manually delineated through photo-interpretation of remote-sensing imagery, informed by one of the authors (OM) and validated by another (DB) from expert knowledge and extensive field experience in coastal dune habitats gained during fieldwork in Portugal, France, Belgium, the Netherlands, Denmark, and Germany. As in previous studies (Bell et al., 2022; Touhami et al., 2022), publicly available ground-level imagery (e.g., Google Street View and Google Earth) was utilized to support annotation. This process yielded 900 polygons, representing nearly 23 million pixels (20-cm resolution) so approximately 920,000 m^2^ of labelled area across 86 images (Table 1).

**Table 1:** Image-based labelling statistics per habitat class.

| Class | Classified Pixels | Polygon count |
|---|---|---|
| Embryonic dune | 1,923,259 | 204 |
| White dune | 6,617,529 | 321 |
| Grey dune | 3,379,873 | 110 |
| Water | 2,577,827 | 18 |
| Sand | 5,661,754 | 83 |
| Shrub/tree | 2,073,442 | 103 |
| Other | 709,814 | 61 |

#### 2.5.2. Fieldwork-based labelling

These fieldwork-derived GCPs were reserved for the independent validation of the final models, as described in Section 2.6.4. Between October 2025 and March 2026, we collected approximately from 61 to 160 GCPs per site across seven independent sites using a stratified random sampling design to ensure coverage of all target classes. Where possible, GCPs were positioned within homogeneous patches of a single cover class, at least 1 m from the habitat boundaries to avoid transition zones and minimise edge effects (Marzialetti et al., 2019). The precise coordinates of each GCP were recorded using real-time kinematic (RTK) Global Navigation Satellite System (GNSS) receiver, ensuring centimetre-level positional accuracy. Habitat class were assigned at each point based on a visual assessment of dominant vegetation, using a list of diagnostic species for each habitat type (detailed in Appendix A).

**Table 2:**
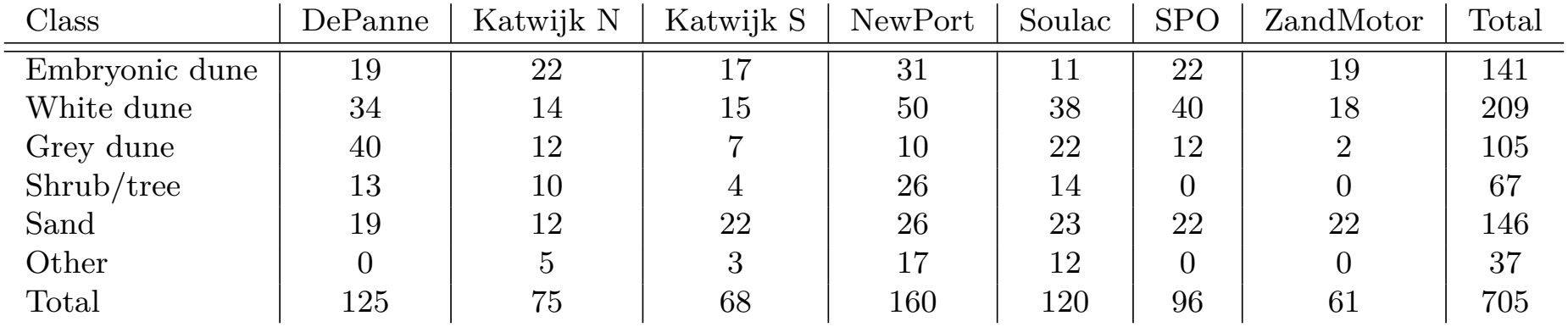
Number of Ground Control Points (GCPs) per site used for field-based habitat classification. De Panne and Newport are located in Belgium, Soulac in France, SPO denotes Sankt Peter-Ording in Germany, and Katwijk North/South and Zand Motor are in the Netherlands

| Class | DePanne | Katwijk N | Katwijk S | NewPort | Soulac | SPO | ZandMotor | Total |
|---|---|---|---|---|---|---|---|---|
| Embryonic dune | 19 | 22 | 17 | 31 | 11 | 22 | 19 | 141 |
| White dune | 34 | 14 | 15 | 50 | 38 | 40 | 18 | 209 |
| Grey dune | 40 | 12 | 7 | 10 | 22 | 12 | 2 | 105 |
| Shrub/tree | 13 | 10 | 4 | 26 | 14 | 0 | 0 | 67 |
| Sand | 19 | 12 | 22 | 26 | 23 | 22 | 22 | 146 |
| Other | 0 | 5 | 3 | 17 | 12 | 0 | 0 | 37 |
| Total | 125 | 75 | 68 | 160 | 120 | 96 | 61 | 705 |

### 2.6. Machine learning framework: training, testing, selection and independent validation

#### 2.6.1. Model training

We used the Random Forest algorithm (Breiman, 2001) to classify coastal habitats based on the image-based labels. Random Forest is widely used for habitat classification and can accommodate non-linear interactions, high data dimensionality and correlated predictors (Agrillo et al., 2023; Marzialetti et al., 2019; Belgiu and Drăguţ, 2016). Given the size of the dataset and our focus on model comparison and variable selection, models were fitted using the default hyper-parameter settings of the ranger package (Wright et al., 2019) to optimize computation time. The model selection procedure is summarised in Figure 3.

**Figure 3:**
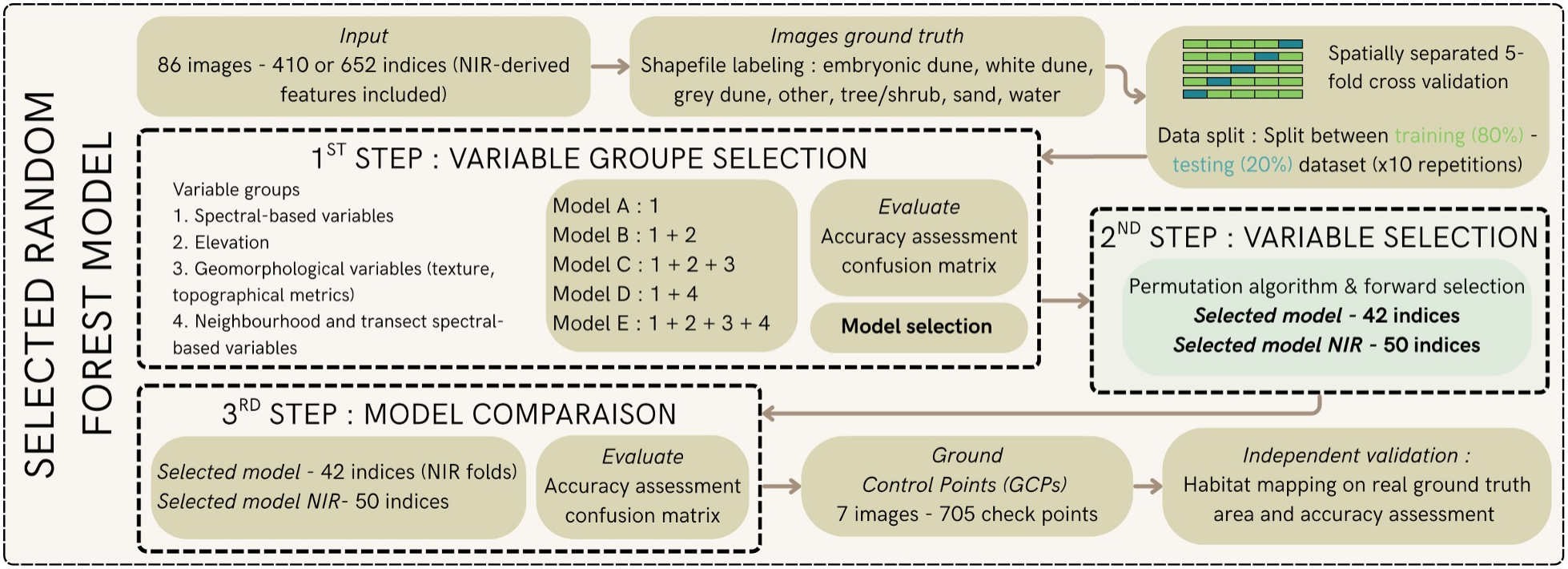
Detailed flowchart of the procedure for model selection, training, and testing. See Figure 2 for indices illustration and Appendix C for the indices group details. See Figure 4 for details on 2nd step : variable selection.

For each predictor subset (models labelled from A to E, see Figure 3), we trained RF models on pixel-level image-based labels, using 10 repetitions of spatially separated training and testing folds for 5-folds cross-validation implemented using the *BlockCV* package (Valavi et al., 2019) with a block size parameter of 25-km. In each fold and repetition, 80% of the data were used for training and 20% for validation. One set of folds and repetitions was generated for the entire study area and another for the subset of sites with NIR-data (Appendix D). Spatial blocking reduced the risk of overly optimistic model performance due to spatial autocorrelation, as recommended by Ploton et al. (2020) (but see also Wadoux et al. (2021)). Although spatial cross-validation is rarely used in dune habitat mapping (Juel et al., 2015), and may yield lower performance estimates than random cross-validation, it provides a more realistic assessment of model transferability to spatially independent areas with similar environmental conditions.

#### 2.6.2. Variable group selection

The five predictor-subset models (A to E) were compared to assess the relative contribution of geomorphological and neighbourhood variables to dune habitat classification. Model performance was evaluated using the confusionMatrix function in the caret package (Kuhn, 2008). Performance metrics included overall accuracy and class-specific F1-score, sensitivity, precision, and specificity. We calculated the mean and standard deviation of each metric across cross-validation folds and repetitions.

#### 2.6.3. Variable selection

Feature selection followed a multi-stage pipeline (Figure 4). First, we used permutation-based importance to rank the variables in the predictor subsets retained from the preceding analysis (Figure 2). Forward selection was then performed on a class-stratified subsample 10-15% of all pixels. Pixels were subsampled at the polygon level across five repetitions, each using the same five-fold spatial cross-validation procedure. Class-stratified resampling improved class balance and increased the representation of under-represented classes (Chen et al., 2004; Bradter et al., 2022). Polygon-level subsampling reduces computational demand and enables the spatial autocorrelation between neighbouring pixels within the same polygon to be exploited, achieving a high degree of subsampling while maintaining representativeness.

**Figure 4:**
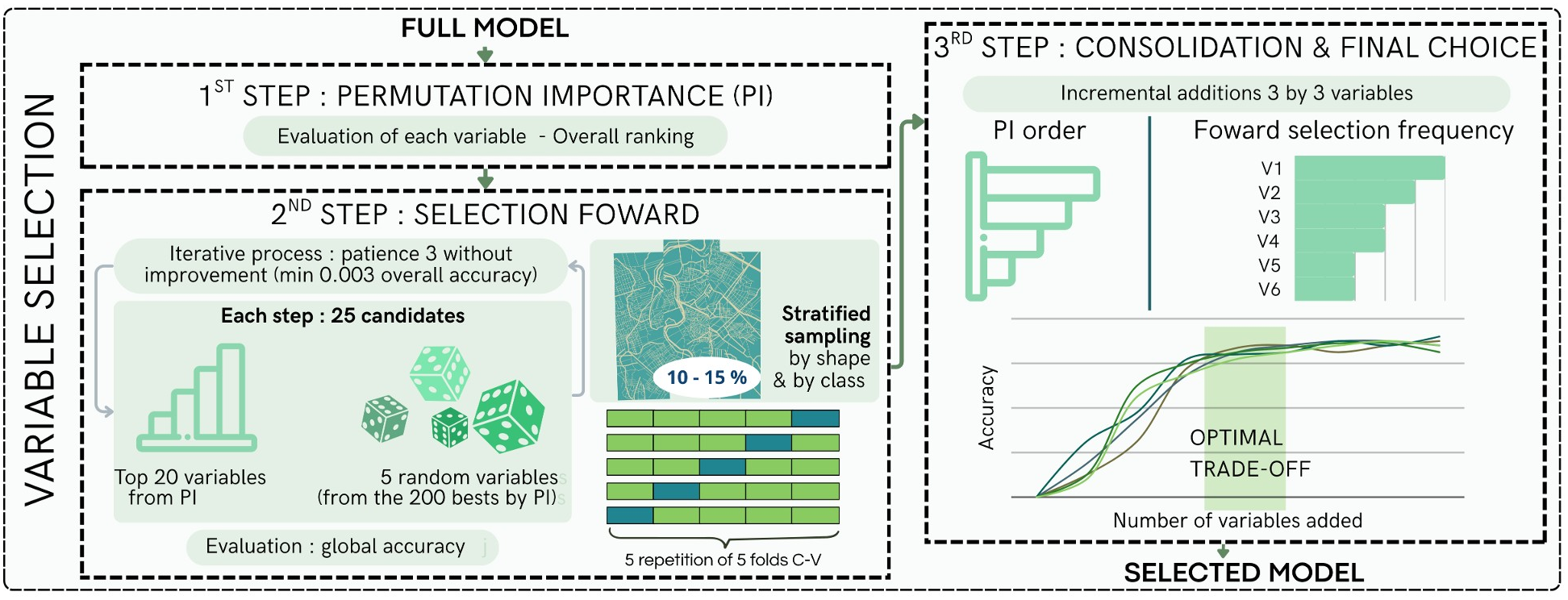
Schematic representation of the variable selection pipeline.

The variables ranked by permutation importance were used to guide a constrained forward feature selection process. At each iteration, the algorithm considered the top 20 predictors (ranked by permutation importance) and five randomly selected predictors for inclusion. We used an accuracy-based forward selection with a patience parameter of three; variables were added only if they improved overall accuracy by more than 0.003.

Following forward selection, variables were ranked by their selection frequency across repetitions. We then iteratively added variables to the model to identify the most parsimonious subset (named "*Selected Model*") that optimized the trade-off between overall accuracy and class-specific sensitivity for the three target dune habitats: embryonic, white, and grey dune. A NIR-based model, designated the "*Selected Model NIR*", was constructed using the same modelling workflow but with a separate variable-selection procedure conducted on a predictor pool that included NIR-derived variables. The resulting model was then robustly compared with the *Selected Model* over the same spatial extent restricted to sites with NIR data. Finally, we generated confidence-filtered maps in which only pixels with a maximum class probability exceeding 30% were retained.

#### 2.6.4. Independent validation using GCPs

The best-performing models, *Selected Model* and *Selected Model NIR*, were independently validated using field-based GCPs (Section 2.5.2) that were not used during model training. We assessed agreement between the predicted class at each GCP location and its field-assigned class. To account for uncertainty and temporal mismatch (Appendix E), we examined the misclassified GCPs using a 2.5-m-radius neighbourhood. A misclassified GCP was considered locally consistent with the prediction if at least one pixel (20 *×* 20 cm) assigned to its field-observed class occurred within 2.5 m of the GCP location.

## 3. Results

### 3.1. Contribution of geomorphological and surrounding variables to coastal dune habitat classification

#### 3.1.1. Model comparison

Classification performance increased consistently as spatial information was progressively incorporated (Table 3). Model A (spectral variables only) produced poor classification performance (overall accuracy = 0.33), indicating that pixel-level spectral information alone was insufficient to discriminate coastal dune habitats at this spatial resolution. Adding elevation variables (Model B) produced the largest improvement (+19 percentage-point in overall accuracy), whereas geomorphological variables (Model C) and contextual variables (Model D) each increased accuracy by a further 6 percentage-point. Combining all predictor groups (410 variables) in Model E resulted in the highest performance for nearly all evaluation metrics, reaching an overall accuracy of 0.71 (SD = 0.02).

**Table 3:** Summary of the mean (SD) accuracy scores for all classes based on the same 5-fold x 10 repetition classification models using all variables (E) and different subsets of variables (spectral (A), spectral + elevation (B), spectral + elevation + geomorphological variables (C), spectral + neighbourhood and transect spectral-based variables (D)). Metrics details of F1-score, specificity, sensitivity, and precision for Annex I HD focus classes (*WD* = White dune, *ED* = Embryonic dune, *GD* = Grey dune). Sensitivity assesses whether positive cases are correctly identified; Specificity evaluates whether negative cases are correctly dismissed; Precision measures the reliability of positive predictions; and the F1-score reflects the balance between identifying positive cases and maintaining prediction precision. Bold values indicate the highest mean performance achieved among models for each metric.

| **Metrics** | **Model A** | **Model B** | **Model C** | **Model D** | **Model E** |
|---|---|---|---|---|---|
| Accuracy | 0.33 (0.02) | 0.52 (0.01) | 0.58 (0.02) | 0.64 (0.02) | **0.71 (0.02)** |
| F1-score *WD* | 0.40 (0.02) | 0.53 (0.02) | 0.61 (0.02) | 0.67 (0.01) | **0.68 (0.01)** |
| F1-score *ED* | 0.08 (0.02) | 0.21 (0.04) | 0.18 (0.06) | 0.20 (0.02) | **0.34 (0.03)** |
| F1-score *GD* | 0.33 (0.04) | 0.36 (0.04) | 0.37 (0.02) | 0.46 (0.03) | **0.56 (0.03)** |
| Specificity *WD* | 0.58 (0.02) | 0.70 (0.02) | 0.71 (0.03) | **0.83 (0.01)** | 0.82 (0.01) |
| Specificity *ED* | 0.96 (0.01) | 0.98 (0.00) | 0.98 (0.00) | 0.98 (0.00) | **0.99 (0.00)** |
| Specificity *GD* | 0.91 (0.01) | **0.93 (0.01)** | 0.93 (0.01) | 0.89 (0.02) | 0.93 (0.02) |
| Sensitivity *WD* | 0.55 (0.04) | 0.66 (0.03) | 0.79 (0.03) | 0.74 (0.02) | **0.79 (0.02)** |
| Sensitivity *ED* | 0.08 (0.02) | 0.18 (0.05) | 0.13 (0.05) | 0.17 (0.02) | **0.26 (0.03)** |
| Sensitivity *GD* | 0.32 (0.04) | 0.32 (0.04) | 0.34 (0.03) | 0.48 (0.03) | **0.54 (0.03)** |
| Precision *WD* | 0.33 (0.02) | 0.46 (0.01) | 0.51 (0.02) | **0.62 (0.01)** | 0.61 (0.01) |
| Precision *ED* | 0.13 (0.02) | 0.33 (0.06) | 0.38 (0.07) | 0.35 (0.05) | **0.59 (0.06)** |
| Precision *GD* | 0.41 (0.03) | 0.47 (0.04) | 0.44 (0.02) | 0.48 (0.03) | **0.61 (0.03)** |

Performance gains differed among habitat classes (Table 3). White dunes had the highest classification performance across models, with the F1-score increasing from 0.40 in Model A to 0.68 in Model E. Grey dunes showed an increase in F1-score, from 0.33 to 0.56. Embryonic dunes remained the most difficult habitat to classify, although their F1-score increased from 0.08 to 0.34. Sensitivity increased from 0.55 to 0.79 for white dunes and from 0.32 to 0.54 for grey dunes, but remained low for embryonic dunes despite increasing from 0.08 to 0.26. Precision increased for all three habitats, particularly for embryonic dunes, for which it increased from 0.13 to 0.59. Thus, predicted embryonic dune pixels were increasingly likely to be correct, although many embryonic dune pixels remained undetected.

#### 3.1.2. Variable selection

Forward selection retained 42 predictors for the final *Selected Model* and 50 predictors for NIR-derived model *Selected Model NIR* (Appendix F). Model performance increased rapidly as first predictors were added and plateaued after approximately 40–45 variables (Figure 5). Additional predictors provided only marginal improvements. Of the predictors retained in the *Selected Model*, four represented contextual environmental variables, 26 were derived from spectral data, and 12 were derived from elevation data (Figure 6). Although fewer elevation-derived predictors were retained, these generally had higher permutation importance. The four contextual variables (distance-based, latitude, and longitude variables) have the highest permutation importance but were not frequently or preferentially selected by the forward selection method. Apart from the contextual environmental variables, no pixel-based / only-pixel-level predictors were retained as all other selected predictors incorporated neighbourhood or directional spatial information. Neighbourhood descriptors accounted for 26 selected predictors, while directional transect descriptors accounted for 12. These results indicate that spatially aggregated spectral and geomorphological information contributed more to habitat discrimination than pixel-level information alone.

**Figure 5:**
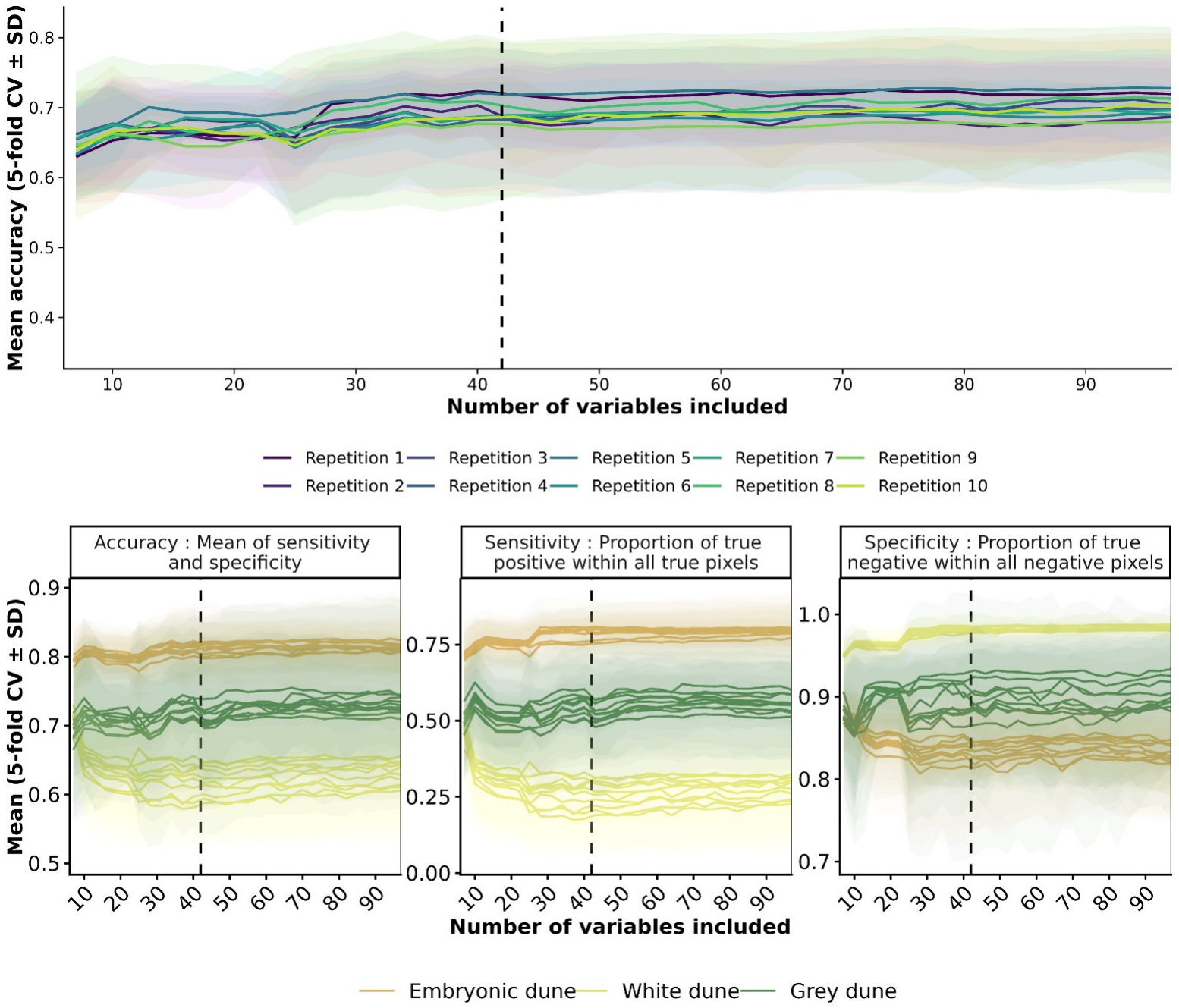
Mean overall accuracy and class-specific metrics calculated based on the number of variables included in the model. The vertical dotted line indicates the number of variables (42) included in the *Selected model*. Included variable names and order in Figure 6.

**Figure 6:**
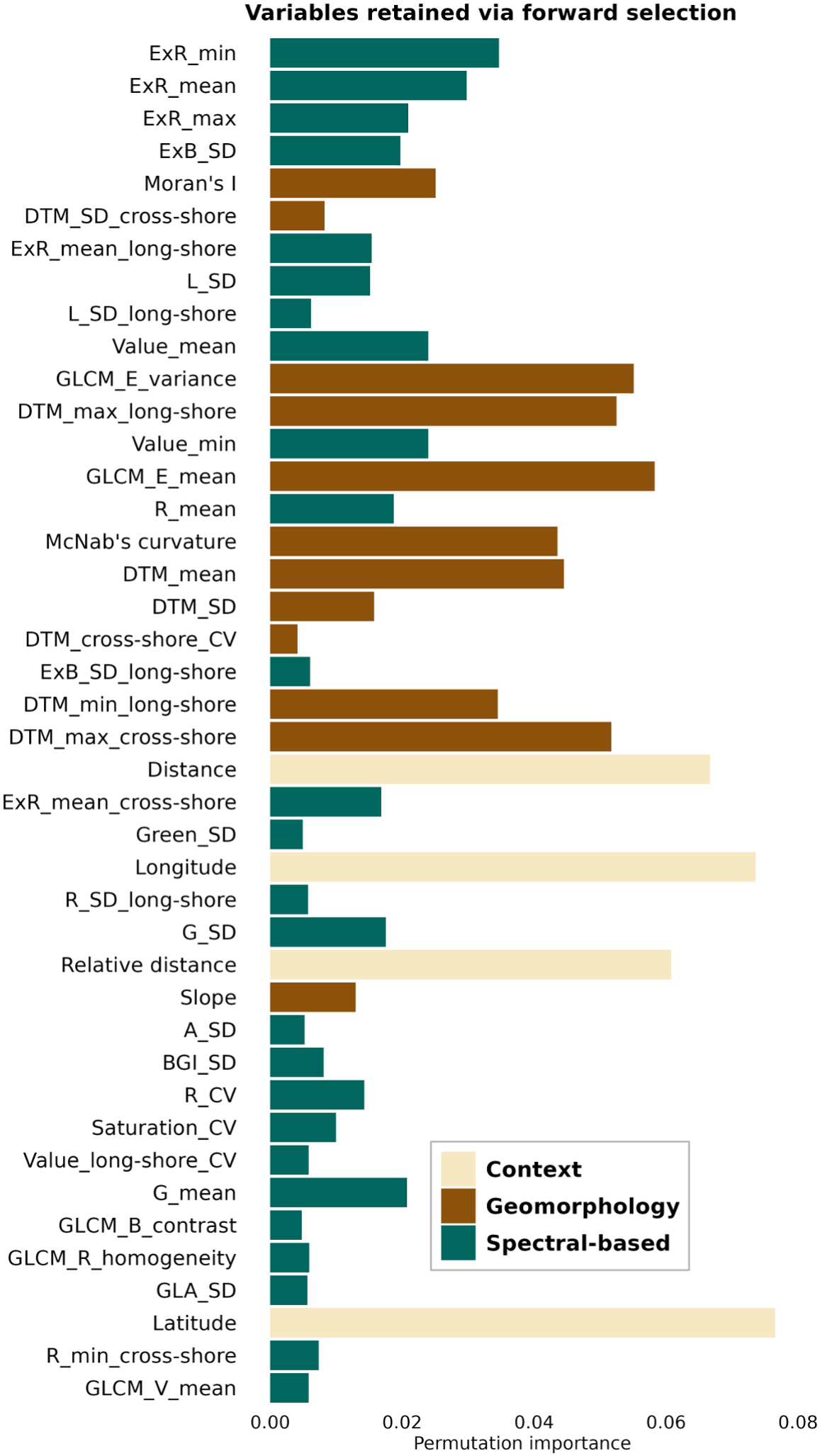
Variables selected in the *Selected model* by forward selection methods on 5-folds x 5 repetitions ordered by the higher retained frequency. X-axis presents the variables relative contribution obtain by permutation importance calculated on the full dataset. Permutation variable importance measure, by its definition, reflects the improvement in predictive ability if a variable is used for making the prediction. NIR-based feature selection figure is available in Appendix F.

### 3.2. Contribution of NIR data to coastal dune habitat classification

The *Selected Model NIR*, based on 50 variables selected through an independent variable-selection procedure that included NIR-derived predictors (Fig. Appendix F), was robustly compared with the *Selected Model* to assess the contribution of NIR data, using the same cross-validation folds restricted to sites for which NIR data were available (Fig. Appendix D). Including NIR-derived variables increased overall accuracy from 0.66 to 0.70 (Table 4). Performance gains differed among habitats. Grey dunes showed the largest improvement with F1-score increasing from 0.45 to 0.52, whereas white dunes detection remained largely unchanged. Performance for embryonic dunes improved only slightly, with the F1-score increasing from 0.11 to 0.14. Both models showed low sensitivity for embryonic dunes, ranging from 0.10 to 0.13.

**Table 4:** Summary of mean (SD) accuracy scores for all classes based on 5-fold, 10-repetition classification models using the *Selected Model* (42 variables) and *Selected model NIR* (50 selected variables including NIR-based features), see Table 3 for metrics description.

| **Metrics** | ***Selected Model* on NIR fold** | ***Selected model NIR*** |
|---|---|---|
| Accuracy | 0.66 (0.02) | **0.70 (0.01)** |
| F1-score*WD* | 0.68 (0.01) | **0.68 (0.02)** |
| F1-score *ED* | 0.11 (0.03) | **0.14 (0.03)** |
| F1-score *GD* | 0.45 (0.03) | **0.52 (0.03)** |
| Specificity *WD* | 0.78 (0.02) | **0.80 (0.02)** |
| Specificity *ED* | **0.99 (0.00)** | 0.99 (0.00) |
| Specificity *GD* | 0.89 (0.02) | **0.93 (0.01)** |
| Sensitivity *WD* | **0.80 (0.02)** | 0.79 (0.03) |
| Sensitivity *ED* | 0.10 (0.03) | **0.13 (0.04)** |
| Sensitivity *GD* | 0.48 (0.03) | **0.52 (0.04)** |
| Precision *WD* | 0.60 (0.01) | **0.61 (0.02)** |
| Precision *ED* | 0.37 (0.05) | **0.44 (0.04)** |
| Precision *GD* | 0.49 (0.05) | **0.55 (0.03)** |

### 3.3. Performance and validation of the selected classification models

#### 3.3.1. Model performance : images-based performance of the Selected Model and Selected Model NIR

The *Selected Model* and *Selected Model NIR* maintained similar classification performance despite a substantial reduction in the number of predictors, from 410 to 42 and from 652 to 50, respectively (Table 5). The overall accuracy of the *Selected Model* was one percentage point lower than the full model (0.70 versus 0.71). Classification performance differed between habitats. White dunes were classified most accurately (F1-score = 0.70), followed by grey dunes, which showed intermediate performance (F1-score = 0.54), whereas embryonic dunes remained the most challenging habitat to classify (F1-score = 0.29). The overall accuracy of the *Selected Model NIR* was 0.01 higher than that of the *Selected Model*, but its F1-scores for all three focal dune habitats were lower.

**Table 5:** Summary of mean (SD) accuracy scores for all classes based on 5-fold, 10-repetition classification models using the *Selected Model* and the *Selected Model NIR* with a minimum probability of of 30% for dominant class by pixels, see Table 3 for metrics description.

| **Metrics** | ***Selected model*** | ***Selected model NIR*** |
|---|---|---|
| Accuracy | 0.70 (0.02) | 0.71 (0.01) |
| F1-score*WD* | 0.70 (0.01) | 0.68 (0.02) |
| F1-score *ED* | 0.29 (0.04) | 0.11 (0.01) |
| F1-score *GD* | 0.54 (0.04) | 0.53 (0.03) |
| Specificity *WD* | 0.83 (0.02) | 0.81 (0.02) |
| Specificity *ED* | 0.99 (0.00) | 0.99 (0.00) |
| Specificity *GD* | 0.91 (0.03) | 0.93 (0.01) |
| Sensitivity *WD* | 0.79 (0.02) | 0.78 (0.03) |
| Sensitivity *ED* | 0.20 (0.04) | 0.07 (0.01) |
| Sensitivity *GD* | 0.55 (0.02) | 0.53 (0.04) |
| Precision *WD* | 0.63 (0.02) | 0.61 (0.02) |
| Precision *ED* | 0.52 (0.06) | 0.35 (0.02) |
| Precision *GD* | 0.54 (0.09) | 0.54 (0.03) |

The confusion matrices (Tables 6, 7) and the example in Figure 7 indicated that most misclassification occurred among ecologically adjacent dune habitats. White dunes achieved the highest recall among the Annex I habitat classes (79%), followed by grey dunes (55%), while embryonic dunes remained poorly detected (20%) (Table 6). Embryonic dune predictions were predominantly with white dune class pixels (62%). Grey dune predictions also included a substantial proportion of white dune pixels (31%) and shrub/tree pixels (8%). Sand and water predictions showed high precision, with approximately 93% of predicted pixels belonging to their respective classes. The shrub/tree class also achieved relatively high precision (73%) and was rarely confused with sand, water, or embryonic dunes. The heterogeneous composition of the "Other" class likely contributed to its comparatively low true prediction (25%).

**Figure 7:**
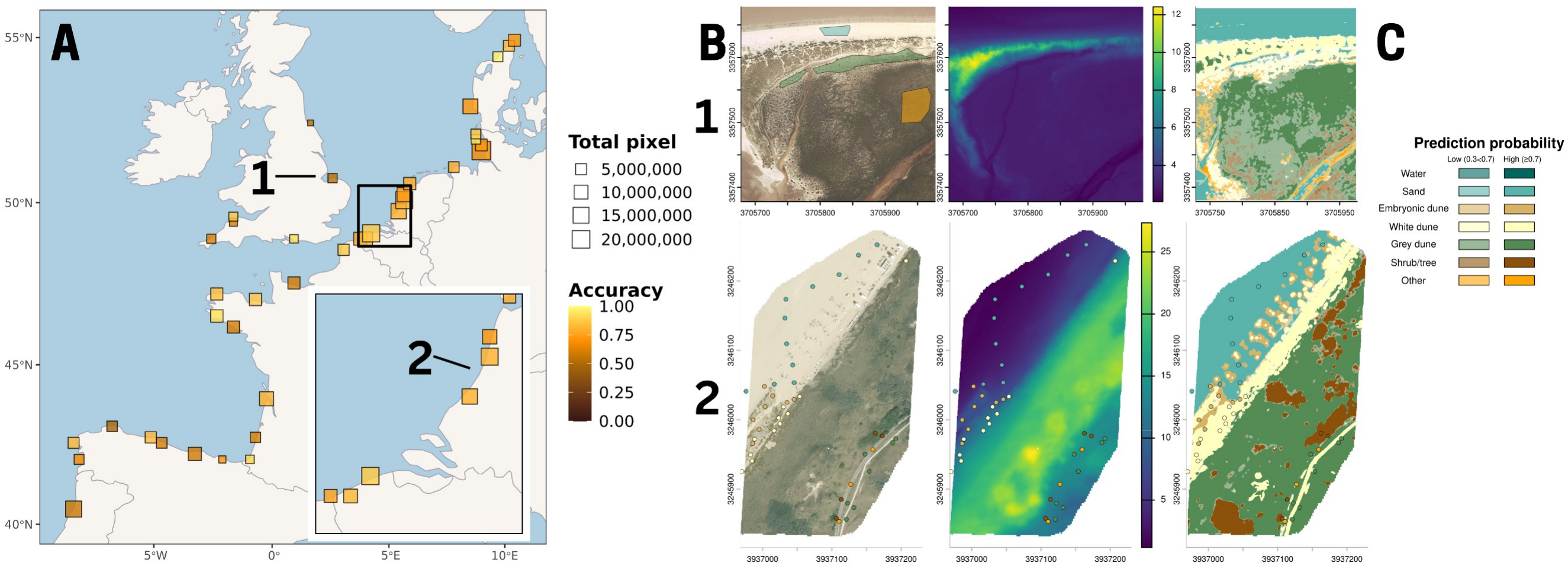
(A) Spatial distribution of classification accuracy across study sites. Accuracy represents the mean classification accuracy obtained for group of 20-km images across the 10 model repetitions. (B) Examples of model predictions for: (1) an image-based labelled site (Holkham Beach, United Kingdom), including an aerial orthophoto (RGB + NIR, 20 cm resolution, acquired in summer 2024), an elevation model (1 m resolution, acquired in winter 2023), and the predicted probability map produced by the *Selected Model NIR* (repetition 1); and (2) an independent ground-truth site (Katwijk South 2, The Netherlands), including an aerial orthophoto (RGB + NIR, 25 cm resolution, acquired in summer 2025), an elevation model (2 m resolution, acquired in 2025), and the predicted probability map produced by the *Selected Model NIR*. Points correspond to field-based ground control points (GCPs) recorded during site visits and are displayed with a radius of 3 m. Additional prediction maps for independent ground-truth sites are provided in Appendix E. (C) Common legend used throughout the prediction maps. Colours indicate the predicted class, while lighter shades represent lower predicted probabilities.

**Table 6:** Precision table with mean (SD) in percentage by class (*WD* - White dune, *ED* - Embryonic dune, *GD* - Grey dune, *ST* - Shrubs/trees), with True Class and Predicted Class for the 5-folds x 10 repetitions for the *Selected model* with a minimum probability by dominant class of 30%. Correct classifications are shown in bold along the diagonal.

|  |  | **Predicted class** |  |  |  |  |  |  |
|  |  | ***WD*** | ***ED*** | ***GD*** | **Sand** | **ST** | **Water** | **Other** |
|---|---|---|---|---|---|---|---|---|
| **T Class** | ***WD*** | **78.72 (2)** | 61.68 (5) | 30.85 (2) | 1 (0) | 15.34 (2) | 0 (0) | 18.75 (14) |
|  | ***ED*** | 2.62 (0) | **19.99 (4)** | 0.93 (0) | 1.96 (2) | 0 (0) | 0.02 (0) | 0.91 (0) |
|  | ***GD*** | 10.37 (2) | 5.24 (3) | **54.99 (2)** | 0.54 (0) | 3.98 (1) | 0 (0) | 43.42 (23) |
|  | **Sand** | 0.76 (0) | 11.93 (2) | 0.48 (0) | **93.52 (2)** | 0.13 (0) | 5.67 (3) | 1.84 (0) |
|  | **ST** | 5.98 (1) | 0.22 (0) | 8.06 (1) | 0.02 (0) | **73.34 (2)** | 0.06 (0) | 9.21 (4) |
|  | **Water** | 0 (0) | 0 (0) | 0 (0) | 2.39 (0) | 0.02 (0) | **93.17 (2)** | 0.81 (0) |
|  | **Other** | 1.56 (0) | 0.95 (0) | 4.7 (1) | 0.58 (0) | 7.19 (2) | 1.07 (1) | **25.05 (22)** |

**Table 7:** Precision table with mean (SD) in percentage by class (*WD* - White dune, *ED* - Embryonic dune, *GD* - Grey dune, *ST* - Shrubs/trees), with True Class and Predicted Class for the 5-folds x 10 repetitions for the *Selected Model NIR* with a minimum probability by dominant class of 30%. Bold text indicates the percentage of classes correctly predicted.

|  |  | **Predicted class** |  |  |  |  |  |  |
|  |  | ***WD*** | ***ED*** | ***GD*** | **Sand** | **ST** | **Water** | **Other** |
|---|---|---|---|---|---|---|---|---|
| **T Class** | ***WD*** | **78.38 (3)** | 72.93 (7) | 35.13 (4) | 1.5 (0) | 12.08 (8) | 0 (0) | 13.61 (2) |
|  | ***ED*** | 2.73 (0) | **6.65 (1)** | 0.16 (0) | 0.9 (0) | 0 (0) | 0 (0) | 0.26 (0) |
|  | ***GD*** | 10.27 (2) | 8.52 (6) | **52.72 (4)** | 0.57 (0) | 4.4 (1) | 0 (0) | 18.81 (4) |
|  | **Sand** | 1.04 (0) | 10.85 (2) | 0.37 (0) | **96.41 (0)** | 0 (0) | 0.63 (1) | 3.03 (0) |
|  | **ST** | 4.34 (1) | 0.57 (0) | 8.77 (1) | 0 (0) | **74.64 (8)** | 0 (0) | 10.02 (2) |
|  | **Water** | 0 (0) | 0 (0) | 0 (0) | 0.22 (0) | 0 (0) | **93.26 (8)** | 0.24 (0) |
|  | **Other** | 3.24 (1) | 0.48 (0) | 2.85 (0) | 0.39 (0) | 8.88 (1) | 6.11 (7) | **54.03 (3)** |

A similar pattern was observed for the *Selected Model NIR* (Table 7), but true prediction for embryonic dunes was markedly lower (7%), with 73% of embryonic dune pixels predicted that are white dunes pixels. By contrast, true prediction for the "Other" class increased to 54%.

#### 3.3.2. Model independent validation : field-based ground control points (GCPs) with the Selected Model and Selected Model NIR

Overall classification on the field-based GCPs validation dataset performed similarly as the image-based validation (Table 8), and reached an overall accuracy of 0.72. The F1-score for embryonic dune is higher in the proximity-adjusted GCP validation than in the image-based validation. However, these values are not directly comparable because the GCP prediction was considered correct when the observed class occurred within the 2.5-m radius around the sampling point. Despite this high local agreement, embryonic dune cover appeared to be underestimated in some validation areas, including Sankt Peter-Ording, Germany (Appendix E). Grey dunes showed lower agreement in the GCP validation. Except for Katwijk sites (The Netherlands), grey dunes were rarely predicted at the field-validation sites (Appendix E).

**Table 8:** Classification performance, overall accuracy scores and metrics for Annex I HD focus classes (*WD* = White dune, *ED* = Embryonic dune, *GD* = Grey dune) based on 7 ground truth validation sites using *Selected Model* or *Selected Model NIR* based on layer availability, see Table 3 for metrics description.

| **Metrics** |  |
|---|---|
| Accuracy | 0.72 |
| F1 Score *WD* | 0.70 |
| F1 Score *ED* | 0.81 |
| F1 Score *GD* | 0.45 |
| Specificity *WD* | 0.70 |
| Specificity *ED* | 0.98 |
| Specificity *GD* | 0.98 |
| Sensitivity *WD* | 0.97 |
| Sensitivity *ED* | 0.72 |
| Sensitivity *GD* | 0.34 |
| Precision *WD* | 0.55 |
| Precision *ED* | 0.91 |
| Precision *GD* | 0.69 |

#### 3.3.3. Spatial distribution of classification accuracy across different site

Figure 7 illustrates the spatial variation in classification accuracy across the study sites. Overall, classification performance was highly heterogeneous (also see differences in metrics by sub-zones Appendix G), with some sites consistently exhibiting lower accuracies than others. Panel B presents an example corresponding to one of the lowest mean accuracies observed among the image-based labelled sites across all repetitions (mean accuracy = 0.175). Despite the low overall performance, the predicted probability map indicates that many misclassified pixels were associated with low prediction confidence. For example, several areas belonging to the grey dune class were assigned with low probabilities to white dune, reflecting uncertainty in the model predictions rather than confident misclassification. The figure also highlights confusion between grey dune and wetland classes, suggesting a substantial spectral and/or structural overlap between these habitats in certain environmental contexts.

## 4. Discussion

### 4.1. Main findings and contribution

To our knowledge, this study represents the first attempt to classify coastal dune habitats both across the Atlantic biogeographic region and at fine spatial resolution, using habitat classes consistent with Annex I of the Habitats Directive. Classification performance increased substantially when elevation, geomorphological, and spatial-context variables were added to spectral information, reaching an overall accuracy of 0.70. However, performance remained habitat-dependent: white dunes were classified most consistently, grey dunes showed intermediate performance, and embryonic dunes remained difficult to detect. NIR-derived variables produced a modest increase in overall accuracy, evaluated on the same limited dataset, but did not consistently improve the classification of the three target dune habitats. These results indicate that broad-scale discrimination of dune habitats cannot rely on spectral information alone and benefits from incorporating the environmental and spatial context in which habitats occur. By relying primarily on freely accessible European spectral and elevation datasets, our framework demonstrates the potential for producing spatially explicit habitat products over large geographic extents. The use of spatially blocked cross-validation and independent field observations provides a conservative assessment of transferability, while highlighting significant variations in predictive ability between habitats and regions.

### 4.2. Habitat discrimination relies on landscape context, not spectral response alone

The improved performance of models for coastal habitat discrimination by the incorporation of elevation and spatial information supports previous evidence (Schmidt et al., 2004; Agrillo et al., 2023; Cruz et al., 2023). The novelty of our demonstration is that the retention of the spatial context, with neighbourhood- and transect-based variables, indicates that dune habitats are characterised partly by their spatial configuration, rather than by isolated spectral signatures. This is consistent with the eco-geomorphological feedbacks processes in dunes, where dominant dune-building species such as *Ammophila arenaria* and *Elytrigia juncea* influence sediment deposition and dune morphology, thereby contributing to the spatial structure of the habitats they occupy (Moore et al., 2025; Hesp, 1989; Maun, 2009; Bonte et al., 2021). The contribution of spatial and geomorphological predictors should nevertheless not be interpreted as evidence that these patterns are generated exclusively by vegetation. They may also integrate variation in sediment availability, exposure, coastal position, management, and disturbance (Maun, 2009).

Dune habitat discrimination did not require a large number of complex spectral descriptors. The retained predictors represented broad radiometric gradients related to brightness (L, Value), colour intensity (Saturation), vegetation abundance (Green, A, G, GLA) and substrate condition (B, ExB, BGI, ExR). These gradients correspond to major environmental transitions across dune systems, including those from wet to dry substrates, mineral to more organic surfaces, and sparse pioneer vegetation to denser vegetation. For example, vegetation-related indices, such as GLA, increased from sandy beach and embryonic dunes towards more densely vegetated grey dunes and shrub/tree cover. The interpretation of individual predictors nevertheless requires caution as many indices are likely to be correlated. Rather than focusing on individual predictors, interpretations at the predictor-group level are likely to be more robust. Across all analyses, the strongest performance gains resulted from incorporating elevation and spatial-context information, indicating that coastal dune habitats are better characterised by their eco-geomorphological setting than by pixel-level spectral information alone.

### 4.3. Comparison with previous coastal dune-mapping approaches

Previous high-resolution studies have generally focused on individual sites or limited regions, allowing detailed local calibration but providing less evidence of transferability at larger scale (Schmidt et al., 2004; Juel et al., 2015; Laporte-Fauret et al., 2020; Agrillo et al., 2023). Using spectral and elevation predictors, Schmidt et al. (2004) classified habitats on a Dutch coastal dune island and obtained an overall accuracy of approximately 0.40, which increased to 0.58 using a multi-step approach. Juel et al. (2015) obtained an overall accuracy of 0.54 when classifying vegetation-height classes in Danish coastal dunes using spectral, elevation, GLCM, and geomorphological variables evaluated by spatial block cross-validation. As in that study, our use of spatially separated validation blocks provides a more conservative assessment of transferability than random pixel- or polygon-based cross-validation. With such polygon-based cross-validation, our accuracy was 0.82 (data not shown). Recent locally calibrated studies have reported higher accuracies. In France, Laporte-Fauret et al. (2020) classified plant communities and sand-cover classes from 1-m hyperspectral imagery with an overall accuracy of 0.83 - 0.92. In a Mediterranean dune system, Agrillo et al. (2023) used UAV-derived spectral, environmental and landscape metrics at 10-m resolution to classify EUNIS habitats reaching an overall accuracy of approximately 0.79. That study also identified the surrounding spatial context and shoreline distance as informative predictors. However, the single-site designs, use of hyperspectral or UAV data, and differences in validation procedures limit direct comparison with the performance and geographic scope of the present model.

Our classification also differs from many previous studies by directly targeting Annex I dune habitats rather than broader vegetation or land-cover classes. This thematic resolution is ecologically and legally relevant because embryonic, white, and grey dunes represent related but distinct stages or states within the coastal dune system. However, a finer thematic resolution also increases the risk of confusion between habitats connected by continuous vegetation and geomorphological transitions. EUNIS similarly includes detailed thematic habitat classes, but its mapping products are designed at a much broader spatial scale (50 × 50 km) (Bensettiti et al., 2004), where such fine-scale habitat distinctions are not necessarily resolved spatially. Our approach therefore complements broader European classification frameworks such as EUNIS by providing finer thematic detail on sandy coastal habitats at a spatial scale more appropriate for distinguishing closely related dune habitat types.

### 4.4. Habitat-specific performance and ecological continua

Classification performance differed substantially among the three target habitats, reflecting their contrasting ecological and spatial characteristics. White dunes were classified most consistently, likely because their prevalence in the dataset, their characteristic vegetation, structure, and pronounced dune morphology provide a relatively distinctive combination of predictors (Maun, 2009). Embryonic dunes were more difficult to discriminate, consistent with their small size, dynamic position, and sensitivity to short-term changes in sediment deposition, vegetation establishment, and erosion (Moore et al., 2025). Their main confusion with white dunes and sandy beach is consistent with the transitional character between unvegetated beach and established foredunes. Their conservative classification may limit false-positive predictions, but also leads to under-representation of their spatial extent. Grey dunes showed intermediate performance but substantial confusion with white dunes and shrub or tree vegetation. This may reflect the inherited landform structure from the precessing dynamic states (2110, 2120) and the broader vegetation diversity from relatively open grassland to denser vegetation approaching shrub cover. These grey dunes therefore lacks a single, consistent spectral or structural signature across the Atlantic biogeographic region (Gaudillat et al., 2018; European Commission, 2013; Torca et al., 2019). The residual “Other" class had low classification performance, but grouped heterogeneous features such as rocks, vehicles, parking areas, and beach infrastructure. The low performance of this residual class therefore does not necessarily indicate an equivalent limitation in discrimination among the focal dune habitats.

More generally, classifying coastal dunes into discrete Annex I categories simplifies continuous ecological and geomorphological gradients shaped by, among other, sediment availability, wind exposure, succession, management, and human pressures (Maun, 2009). Boundaries between embryonic, white, and grey dunes may therefore be intrinsically difficult to define at fine spatial resolution, particularly where vegetation development and geomorphological transitions are gradual. Some apparent classification errors may consequently reflect uncertainty in assigning discrete habitat boundaries rather than complete ecological mismatches.

### 4.5. Transferability and sources of uncertainty

Spatially blocked validation demonstrates transferability to spatially independent areas within the study domain. It does not however imply uniform performance across the Atlantic biogeographic region. Geographic variation in performance (Appendix G and Figure 7) likely reflects at least partially differences in habitat expression (Moore et al., 2025; Doing, 1985), variation in phenotype, and genotype of dominant engineer species (Höfer et al., 2026) as well as species composition, vegetation structure, dune morphology, sediment availability, and environmental conditions (van Puijenbroek et al., 2017; Hesp, 1989; Reijers et al., 2021). The geographic heterogeneity in model performance indicates that classification accuracy partially depends on regional differences and should therefore be evaluated within specific biogeographic and habitat contexts. Latitude and longitude, two of the most important predictor (permutation importance), were included as contextual predictors to account partly for systematic spatial variation not represented by spectral and geomorphological variables. However, geographic coordinates may also capture differences in imagery, sampling intensity, management, or other spatially structured factors, and should not be interpreted as direct ecological drivers.

Data heterogeneity represents an additional source of uncertainty. Temporal mismatches between spectral and elevation datasets (up to 10 years in some of our UK sites and 17 years in parts of Germany (Appendix B)), together with differences in acquisition date, phenology, spatial resolution, radiometric properties, and environmental conditions, are particularly relevant in dynamic dune systems (Maun, 2009; Walker et al., 2017). While certain sites were kept to avoid geographic gaps, this may have been at the cost of model performance. Models were trained on airborne imagery, so applicability to other data, such as UAV imagery (SPO), may be limited. Despite data inconsistency, our model achieves good performance, highlighting its robustness, while suggesting that its performance could be further improved when higher-quality data are available.

NIR information provided a modest additional contribution, increasing overall accuracy from 0.66 to 0.70 when evaluated on the same restricted folds, but did not resolve the main habitat-specific limitations. Nevertheless, models incorporating NIR data were trained on a limited number of sites, with larger spatial gap, as NIR images were less consistently available than RGB images. Future models could benefit from expanding temporal and geographically NIR band coverage, which may improve classification, particularly in currently under-represented regions.

Independent field validation provided complementary evidence of spatial correspondence but should not be considered directly equivalent to pixel-based validation. The proximity-adjusted approach, that seeks to compensate for the time lag or spatial misalignment between the data, allowed local agreement within a 2.5-m radius and therefore assesses a different aspect of model performance. Its overall accuracy of 0.72 and the high F1-score for embryonic dunes therefore indicate local spatial correspondence rather than equivalent point-level or area-based classification accuracy (Appendix E). Grey dunes, by contrast, were under-represented in predictions at most field-validation sites, except at Katwijk, indicating that the intermediate average performance of this habitat did not extend uniformly across sites.

Finally, predicted class probabilities should be interpreted as model-derived relative support for each class rather than as calibrated probabilities of correct classification. Probability calibration was not evaluated, and the 0.30 threshold used to filter low-confidence predictions represents a pragmatic classification criterion rather than a validated probability of correctness. Probability maps may nevertheless be useful for identifying areas of low confidence and prioritising field verification, but the threshold should be adapted and validated for specific monitoring applications.

### 4.6. Implications for habitat mapping and monitoring

The present framework provides a spatially explicit basis for supporting large-scale EU Habitats Directive monitoring and respond to the broader need for harmonised, spatially consistent monitoring methods able to support both nature conservation policy and the design of intervention strategies (Delbosc et al., 2021). However, mapped classes and model probabilities do not directly quantify habitat condition or conservation status. Their use for regulatory reporting would therefore require complementary information on habitat structure, function, and characteristic species, together with further validation. Probability maps and class-specific accuracy estimates should accompany final habitat maps, rather than presenting all classified pixels as equally reliable. Future development should prioritize geographically and temporally matched training data, particularly in under-represented regions, and evaluate alternative modelling approaches based on the same approach with eco-geomorphological signatures, such as support vector machines and neural networks analysis successfully implemented in other coastal ecosystems studies (Ryan et al., 2025; Medina Machin et al., 2019; Perez-Harguindeguy et al., 2016). More broadly, improving the consistency of input data and expanding independent field validation may be more important for increasing transferability than simply increasing model complexity. Beyond static habitat mapping, the framework may also support the analysis of spatio-temporal habitat dynamics when repeated imagery and elevation datasets are available. Time series of predictions could help quantify changes in the extent and spatial distribution of key dune habitats, including priority habitats such as grey dunes, and assess their responses to environmental change, coastal management, or restoration interventions. Such applications would, however, require temporally consistent input data and dedicated validation strategies.

Overall, the study demonstrates that fine-scale mapping of Annex I coastal dune habitats across a broad biogeographic region can be achieved using mainly existing spectral and elevation datasets. The main methodological contribution is the integration of geomorphological and spatial-context information, which substantially improved classification beyond isolated pixel-level spectral information. The resulting workflow provides a reproducible basis for large-scale habitat mapping, while the habitat- and region-specific differences in performance define where additional data and field validation remain necessary.

## Data statement

Further details on data collection and availability are provided in Appendix B, while the code used for the analyses can be accessed at https://doi.org/10.5281/zenodo.25569009. The complete model implementation, including all resources required to apply the proposed approach to new areas, is publicly available at https://github.com/OraneM31/Dune_classification_model and in the Zenodo dataset https://doi.org/10.5281/zenodo.25484225.

## Author contributions: CRediT

Dries Bonte: Supervision, Resources, Project administration, Methodology, Conceptualization, Writing – review and editing. Bruno Castelle: Resources, Project administration, Writing – review and editing. Maxime Dahirel: Supervision, Conceptualization, Writing – review and editing. Vincent Marieu: Methodology, Resources, Writing – review and editing. Orane Mordacq: Methodology, Data collection, Investigation, Formal analysis, Conceptualization, Data Curation, Writing – original draft, Writing – review and editing. Malia Scoville: Resources, Writing – review and editing.

## Declaration of generative AI and AI-assisted technologies in the manuscript preparation process

During the preparation of this manuscript, some of the authors used ChatGPT (GPT-5.6 Luna) to improve the language and readability of the text. After using the tool, the authors carefully reviewed and edited the manuscript as necessary and take full responsibility for the content of the publication.

## Appendix description

The Supporting Information contains:

- Appendix A: Definition of the focus habitats following Annex I of the Habitats Directive (HD) Gaudillat et al. (2018); European Commission (2013).
- Appendix B: Table of the input datasets, including their sources, data types, acquisition dates, and original spatial resolutions for the remote sensing data.
- Appendix C: Table of the original spectral and elevation indices, including their references, and the indices calculated in this study.
- Appendix D: Figures illustrating the folds used for model cross-validation of the full dataset and the NIR-based dataset.
- Appendix E: Figures illustrating all sites used for ground-truth validation, including RGB and elevation overviews of each area, ground control points, and model prediction maps.
- Appendix F: Figures illustrating the variable selection for the dataset including NIR-based variables, together with the list of variables included in the *Selected Model NIR*.
- Appendix G: Tables presenting model metrics obtained when applying the *Selected Model* and *Selected Model NIR* to smaller geographic zones.

