## Supplementary information for "Using eco-geomorphological signatures for fine-scale probabilistic mapping: automated classification of Annex I coastal dune habitats across the Atlantic biogeographic region"

### Appendix A. Annex I Habitat Directive description

Table A.1: Description and species characteristics of coastal dune habitat studied following Annex I HD Gaudillat et al. (2018); European Commission (2013). Grey dune subtypes are given bellow.

| **Habitat** | **Description** | **Species mentioned in description** |
| --- | --- | --- |
| 2110 Embryonic shifting dunes | Formation of the coasts of the Atlantic, the North Sea, the Baltic Sea and the Mediterranean, representing the first stages of dune construction, constituted by ripples or raised sand surfaces of the upper beach or by a seaward fringe at the foot of the tall dunes. | *Agropyron junceum, Anthemis maritima, Anthemis tomentosa, Elymus fractus, Eryngium maritimum, Euphorbia peplis, Honkenya peploides, Leymus arenarius, Medicago marina* |
| 2120 Shifting dunes along the shoreline with *Ammophila arenaria* ('white dunes') | Mobile dunes forming the seaward cordon or cordons of dune systems of the coasts of the North Sea, the Baltic, and the Atlantic, the Mediterranean. *Ammophilion arenariae, Zygophyllion fontanesii.* | *Ammophila arenaria, Androcymbium psammophilum, Anthemis maritima, Convolvulus caput-medusae, Cutandia maritima, Cyperus capitatus, Echinophora spinosa, Eryngium maritimum, Euphorbia paralias* |
| 2130 Fixed coastal dunes with herbaceous vegetation ('grey dunes') | Fixed dunes, stabilised and colonised by more or less closed perennial grasslands and abundant carpets of lichens and mosses, from the Atlantic coasts (and the English Channel) between the Straits of Gibraltar and Cap Blanc Nez, and the shores of the North Sea and the Baltic. In the case of the thermo-Atlantic coast, it is logical to include *Euphorbio-Helichrysion* (Pal. 16.222 - thermo Atlantic as far as Brittany), *Crucianellion maritimae* (Pal. 16.223 - Strait of Gibraltar as far as the southern Atlantic near Cape Prior in Galicia).* | *Ephedra distachya, Anacamptis pyramidalis, Artemisia campestris, Bromus hordeaceus, Carex arenaria, Corynephorus canescens, Crucianella maritima, Galium verum, Gentiana campestris* |

*Subtypes Pal. 16.221: Northern grey dunes: fixed dunes of the Baltic, North Sea, Channel and northern Atlantic, with grass communities and vegetation from *Galio-Koelerion albescentis* (*Koelerion albescentis*), *Corynephorion canescentis* p., *Sileno conicae-Cerastion semidecandri*.

Pal. 16.222: Biscay grey dunes (*Euphorbio-Helichrysion stoechadis*): dunes on stabilised humus soil infiltrated by dwarf bushes, of Brittany and the coast of the Bay of Biscay, with *Helichrysum stoechas*, *Artemisia campestris* and *Ephedra distachya*.

Pal. 16.223: Thermo-Atlantic grey dunes (*Crucianellion maritimae):* suffrutescent communities on more or less stabilised soils low in humus of the thermo-Atlantic coasts of Galicia, Portugal and south-western Spain (as far as the Strait of Gibraltar), with *Crucianella maritima* and *Pancratium maritimum*.

Pal. 16.225: Atlantic dune (*Mesobromion*) grasslands: various sandy coastal sites characterised by herbaceous vegetation in the form of calcicole mesoxerocline grasslands, poor in nitrogen, corresponding to the communities of *Mesobromion* found by the sea (penetration of aero haline species); dunal grasslands composed of species characteristic of dry calcareous grasslands (Pal. 34.32).

Pal. 16.226: Atlantic dune thermophile fringes: *Trifolio-Geranietea sanguinei*: *Galio maritimi-Geranion sanguinei*, *Geranium sanguineum formations* (Pal. 34.4) incorporated within grey dune systems of the British Isles and Brittany, on neutro basic soils rich in calcium and poor in nitrogen.

Pal. 16.227: Dune fine-grass annual communities: sparse pioneer formations (Pal. 35.2, 35.3) of fine grasses rich in spring-blooming therophytes characteristic of oligotrophic soils (nitrogen poor sand or very superficial soils, or on xerocline to xerophile rocks) (*Thero-Airion* p., *Nardo-Galion saxatile* p., *Tuberarion guttatae* p.)

### Appendix B. Remote sensing data collection

Table B.1: Data collection, data are mainly collected from freely available country resources, except for Belgium Lidar, available upon request. Comp. stand for compression of the original file and Resol. for the original resolution. When multiple date exist in the Year column, it mean that it's depend of th area, some for Resol. W means Winter and S means Summer.

| Country | Data Type | NIR | Resol. | File Type | Comp. | Year | Title | Published By | Link | SRS | Citation |
|---|---|---|---|---|---|---|---|---|---|---|---|
| UK | DTM | - | 1 0.5 | Float32 | LZW | W2023 S2023 S2021 | National LIDAR Programme - LIDAR Tiles DTM | Environment Agency | Link | EPSG:27700 (OSGB36) | © Environment Agency copyright and/or database right 2022. All rights reserved. |
| UK | RGB | Yes | 0.25 0.2 0.1 | Octet | Deflate | S2024 S2023 W2012 | Vertical Aerial Photography Tiles RGBN | Environment Agency | Link | EPSG:27700 (OSGB36) | © Environment Agency copyright and/or database right 2022. All rights reserved. |
| Denmark | RGB | Yes | 0.125 | ECW | | W2024 | Forårsbilleder Ortofoto - GeoDanmark via Datafordeler | GeoDenmark | Link | UTM32_ETRS89 | Data owner: GeoDenmark Data: Forårsbilleder Ortofoto - GeoDanmark Source: Dataforsyningen.dk |
| Denmark | DTM | - | 0.4 | Float32 | Deflate | W2022 W2021 | Danmarks Højdemodel - Terræn | Klimadatastyrelsen | Link | UTM32_ETRS89 | Data owner: Klimadatastyrelsen Data: Danmarks Højdemodel - Terræn Source: Dataforsyningen.dk |
| Germany | DTM | - | 1 | Float32 | .xyz | W2005 | Digitales Geländemodell (DGM1) | GeoBasis-DE | Link | EPSG:25832 - ETRS89 UTM zone 32N | © GeoBasis-DE/LVermGeo SH/ |
| Germany | RGB | Yes | 0.2 | Octet | | W2022 | Digitale Orthophotos - DOP20 - Bodenauflösung 20cm | GeoBasis-DE | Link | EPSG:25832 - ETRS89 UTM zone 32N | © GeoBasis-DE/LVermGeo SH/ |
| Germany | DTM | - | 1 | Float32 | LZW | S2022 | Digitales Geländemodell (DGM1) | LGLN | Link | EPSG:25832 - ETRS89 UTM zone 32N | LGLN (2025) |
| Germany | RGB | Yes | 0.2 | Octet | | S2023 | Digitales Orthophoto (DOP) | LGLN | Link | EPSG:25832 - ETRS89 UTM zone 32N | LGLN (2025) |
| The Netherlands | RGB | Yes | 0.25 | Octet | YCbCr JPEG | S2024 | Aerial photograph | Beeldmateriaal Nederland | Link | EPSG:28992 - Amersfoort RD New | Data owner: Beeldmateriaal Nederland. |
| The Netherlands | DTM | - | 0.5 | Float32 | Deflate | W2023 W2022 | AHN5 DTM ('maaiveld') | Actueel Hoogtebestand Nederland | Link | EPSG:28992 - Amersfoort RD New | AHN5 DTM (2023). [AHN5 DTM ground level]. Source: Dataforsyningen |
| Belgium | RGB | No | 0.4 | JPEG 2000 | | S2021 | Orthofotomozaïek, middenschalig, zomeropnamen, 2021, Vlaanderen | Agentschap Digitaal Vlaanderen | Link | EPSG:31370 - BD72 Belgian Lambert 72 | Data owner: Agentschap Digitaal Vlaanderen |
| Belgium | DTM | - | 0.25 | Float32 | LZW | W2024 | LiDAR najaarsvlucht strand | Afdeling Kust | | EPSG:31370 - BD72 Belgian Lambert 72 | LiDAR najaarsvlucht strand 2024, Afdeling Kust. |
| France | RGB | Yes | 0.2 | JPEG 2000 | | S2024 2023 2021 | © BD ORTHO Base de Données Orthophotographique | IGN-F | Link | Lambert-93 2154 | © BD ORTHO Produced by Institut national de l'information géographique et forestière (IGN-F) |
| France | DTM | - | 1 | Float64 | None | W2024 2023 2022 2021 | © RGE ALTI | IGN-F | Link | Lambert-93 2154 | © RGE ALTI Produced by Institut national de l'information géographique et forestière (IGN-F) |

| Country | Data Type | NIR | Resol. | File Type | Comp. | Year | Title | Published By | Link | SRS | Citation |
|---|---|---|---|---|---|---|---|---|---|---|---|
| Spain | DTM | - | 2 | Float32 | Deflate | 2020<br>2018<br>2017<br>2016<br>2015 | Modelo Digital del Terreno - MDT02 | Instituto Geográfico Nacional | Link | ETRS89 | MDT02-cob2 2015-2021 CC-BY 4.0 Instituto Geográfico Nacional |
| Spain | RGB | No | 0.15 | Octet | YCbCr JPEG | S2023 | Ortofotos PNOA Máxima Actualidad | Instituto Geográfico Nacional | - | ETRS89 | CC-BY 4.0 scne.es 2023 |
| Portugal | DTM | - | 0.5 | Float32 | LZW | S2024 | Dados LiDAR de Portugal continental | Direção-Geral do Território | Link | EPSG:3763 - ETRS89 Portugal TM06 | Direção-Geral do Território Agrupamento Viamapa/S.T.I. Socarto |
| Portugal | RGB | Yes | 0.15 | LAS | LAS | S2024 | Dados LiDAR de Portugal continental | Direção-Geral do Território | Link | EPSG:3763 - ETRS89 Portugal TM06 | Direção-Geral do Território Agrupamento Viamapa/S.T.I. Socarto |

### Appendix C. Spectral and elevation based indices list

Table C.1: List of all indices tried in the context of model building. Citation are provided when applicable.

| Group | Category | Variable name | Description | Citation |
|---|---|---|---|---|
| Spectral-based | Colorspace | Hue | Position of a pixel RGB colour on a chromatic circle | Gonzalez and Woods (2002) |
| | | Saturation | Pixel colour intensity (vivid or muted) | |
| | | Value | Pixel brightness | |
| | | L | Brightness | Sève (2009) |
| | | A | Color axis between green (negative values) and red (positive values) | |
| | | B | Color axis between blue (negative values) and yellow (positive values) | |
| | | R | Red | |
| | | G | Green | |
| | | B | Blue | |
| | Reflectance ratio | BGI | Blue Green Index (B / G) | Zarco-Tejada et al. (2005) |
| | | Green | Red green ratio index (G / R) | Gamon and Surfus (1999) |
| | | NPCI | Normalized Difference Normalized Pigment Chlorophyll Index (R - B) / (R + B) | Mishra and Mishra (2012) |
| | | ExB | Excess Blue index (1.4 R - G) | Meyer and Neto (2008) |
| | | ExG | Excess Green index (2 G - R - B) | Woebbecke et al. (1993) |
| | | ExR | Excess Red index (1.4 B - G) | Guijarro et al. (2011) |
| | | GLA | Green Leaf Area index (2 * G - R - B) / (2 * G + R + B) | Gobron et al. (2002) |
| | | mGRVI | Modified green–red vegetation index ($G^2$ - $R^2$ / $G^2$ + $R^2$) | Bendig et al. (2015) |
| | | NGRVI | (G - R) / (G + R) | Tucker (1979) |
| | | RGBVI | Red green–blue vegetation index ($G^2$ - R * B) / ($G^2$ + R * B) | Bendig et al. (2015) |
| | | VARI | Visible Atmospherically Resistant Index Green (G - R) / (G + R - B) | Gitelson et al. (2002) |
| | | WaterIndex | Water Index (G - B) / (G + B) | Peñuelas et al. (1993) |
| Neighbourhood and transect variables spectral-based | Neighbourhood spectral-based | Hue_CV | Hue coefficient of variation within a 5-meter diameter area | |
| | | Hue_max | Maximum Hue within a 5-meter diameter area | |
| | | Hue_mean | Mean Hue within a 5-meter diameter area | |
| | | Hue_min | Minimum Hue within a 5-meter diameter area | |
| | | Hue_SD | Hue standard deviation within a 5-meter diameter area | |
| | | Saturation_CV | Saturation coefficient of variation within a 5-meter diameter area | |
| | | Saturation_max | Maximum Saturation within a 5-meter diameter area | |
| | | Saturation_mean | Mean Saturation within a 5-meter diameter area | |
| | | Saturation_min | Minimum Saturation within a 5-meter diameter area | |
| | | Saturation_SD | Saturation standard deviation within a 5-meter diameter area | |
| | | Value_CV | Value coefficient of variation within a 5-meter diameter area | |
| | | Value_max | Maximum Value within a 5-meter diameter area | |
| | | Value_mean | Mean Value within a 5-meter diameter area | |
| | | Value_min | Minimum Value within a 5-meter diameter area | |
| | | Value_SD | Value standard deviation within a 5-meter diameter area | |
| | | L_CV | L coefficient of variation within a 5-meter diameter area | |
| | | L_max | Maximum L within a 5-meter diameter area | |
| | | L_mean | Mean L within a 5-meter diameter area | |
| | | L_min | Minimum L within a 5-meter diameter area | |
| | | L_SD | L standard deviation within a 5-meter diameter area | |
| | | A_CV | A coefficient of variation within a 5-meter diameter area | |
| | | A_max | Maximum A within a 5-meter diameter area | |
| | | A_mean | Mean A within a 5-meter diameter area | |
| | | A_min | Minimum A within a 5-meter diameter area | |
| | | A_SD | A standard deviation within a 5-meter diameter area | |
| | | B_CV | B coefficient of variation within a 5-meter diameter area | |
| | | B_max | Maximum B within a 5-meter diameter area | |

| | | |
|---|---|---|
| | B_mean | Mean B within a 5-meter diameter area |
| | B_min | Minimum B within a 5-meter diameter area |
| | B_SD | B standard deviation within a 5-meter diameter area |
| | R_CV | R coefficient of variation within a 5-meter diameter area |
| | R_max | Maximum R within a 5-meter diameter area |
| | R_mean | Mean R within a 5-meter diameter area |
| | R_min | Minimum R within a 5-meter diameter area |
| | R_SD | R standard deviation within a 5-meter diameter area |
| | G_CV | G coefficient of variation within a 5-meter diameter area |
| | G_max | Maximum G within a 5-meter diameter area |
| | G_mean | Mean G within a 5-meter diameter area |
| | G_min | Minimum G within a 5-meter diameter area |
| | G_SD | G standard deviation within a 5-meter diameter area |
| | B_CV | B coefficient of variation within a 5-meter diameter area |
| | B_max | Maximum B within a 5-meter diameter area |
| | B_mean | Mean B within a 5-meter diameter area |
| | B_min | Minimum B within a 5-meter diameter area |
| | B_SD | B standard deviation within a 5-meter diameter area |
| | BGI_CV | BGI coefficient of variation within a 5-meter diameter area |
| | BGI_max | Maximum BGI within a 5-meter diameter area |
| | BGI_mean | Mean BGI within a 5-meter diameter area |
| | BGI_min | Minimum BGI within a 5-meter diameter area |
| | BGI_SD | BGI standard deviation within a 5-meter diameter area |
| | Green_CV | Green coefficient of variation within a 5-meter diameter area |
| | Green_max | Maximum Green within a 5-meter diameter area |
| | Green_mean | Mean Green within a 5-meter diameter area |
| | Green_min | Minimum Green within a 5-meter diameter area |
| | Green_SD | Green standard deviation within a 5-meter diameter area |
| | NPCI_CV | NPCI coefficient of variation within a 5-meter diameter area |
| | NPCI_max | Maximum NPCI within a 5-meter diameter area |
| | NPCI_mean | Mean NPCI within a 5-meter diameter area |
| | NPCI_min | Minimum NPCI within a 5-meter diameter area |
| | NPCI_SD | NPCI standard deviation within a 5-meter diameter area |
| | ExB_CV | ExB coefficient of variation within a 5-meter diameter area |
| | ExB_max | Maximum ExB within a 5-meter diameter area |
| | ExB_mean | Mean ExB within a 5-meter diameter area |
| | ExB_min | Minimum ExB within a 5-meter diameter area |
| | ExB_SD | ExB standard deviation within a 5-meter diameter area |
| | ExG_CV | ExG coefficient of variation within a 5-meter diameter area |
| | ExG_max | Maximum ExG within a 5-meter diameter area |
| | ExG_mean | Mean ExG within a 5-meter diameter area |
| | ExG_min | Minimum ExG within a 5-meter diameter area |
| | ExG_SD | ExG standard deviation within a 5-meter diameter area |
| | ExR_CV | ExR coefficient of variation within a 5-meter diameter area |
| | ExR_max | Maximum ExR within a 5-meter diameter area |
| | ExR_mean | Mean ExR within a 5-meter diameter area |
| | ExR_min | Minimum ExR within a 5-meter diameter area |
| | ExR_SD | ExR standard deviation within a 5-meter diameter area |
| | GLA_CV | GLA coefficient of variation within a 5-meter diameter area |
| | GLA_max | Maximum GLA within a 5-meter diameter area |
| | GLA_mean | Mean GLA within a 5-meter diameter area |
| | GLA_min | Minimum GLA within a 5-meter diameter area |
| | GLA_SD | GLA standard deviation within a 5-meter diameter area |
| | mGRVI_CV | mGRVI coefficient of variation within a 5-meter diameter area |
| | mGRVI_max | Maximum mGRVI within a 5-meter diameter area |
| | mGRVI_mean | Mean mGRVI within a 5-meter diameter area |
| | mGRVI_min | Minimum mGRVI within a 5-meter diameter area |

| | | |
|---|---|---|
| | mGRVI_SD | mGRVI standard deviation within a 5-meter diameter area |
| | NGRVI_CV | NGRVI coefficient of variation within a 5-meter diameter area |
| | NGRVI_max | Maximum NGRVI within a 5-meter diameter area |
| | NGRVI_mean | Mean NGRVI within a 5-meter diameter area |
| | NGRVI_min | Minimum NGRVI within a 5-meter diameter area |
| | NGRVI_SD | NGRVI standard deviation within a 5-meter diameter area |
| | RGBVI_CV | RGBVI coefficient of variation within a 5-meter diameter area |
| | RGBVI_max | Maximum RGBVI within a 5-meter diameter area |
| | RGBVI_mean | Mean RGBVI within a 5-meter diameter area |
| | RGBVI_min | Minimum RGBVI within a 5-meter diameter area |
| | RGBVI_SD | RGBVI standard deviation within a 5-meter diameter area |
| | VARI_CV | VARI coefficient of variation within a 5-meter diameter area |
| | VARI_max | Maximum VARI within a 5-meter diameter area |
| | VARI_mean | Mean VARI within a 5-meter diameter area |
| | VARI_min | Minimum VARI within a 5-meter diameter area |
| | VARI_SD | VARI standard deviation within a 5-meter diameter area |
| | WaterIndex_CV | WaterIndex coefficient of variation within a 5-meter diameter area |
| | WaterIndex_max | Maximum WaterIndex within a 5-meter diameter area |
| | WaterIndex_mean | Mean WaterIndex within a 5-meter diameter area |
| | WaterIndex_min | Minimum WaterIndex within a 5-meter diameter area |
| | WaterIndex_SD | WaterIndex standard deviation within a 5-meter diameter area |
| Transect spectral-based | Hue_max_C | Maximum Hue in a cross-shore transect of 5-meter range |
| | Hue_max_L | Maximum Hue in a long-shore transect of 5-meter range |
| | Hue_mean_C | Mean Hue in a cross-shore transect of 5-meter range |
| | Hue_mean_L | Mean Hue in a long-shore transect of 5-meter range |
| | Hue_min_C | Minimum Hue in a cross-shore transect of 5-meter range |
| | Hue_min_L | Minimum Hue in a long-shore transect of 5-meter range |
| | Hue_SD_C | Hue standard deviation in a cross-shore transect of 5-meter range |
| | Hue_SD_L | Hue standard deviation in a long-shore transect of 5-meter range |
| | Hue_CV_C | Hue coefficient of variation in a cross-shore transect of 5-meter range |
| | Hue_CV_L | Hue coefficient of variation in a long-shore transect of 5-meter range |
| | Saturation_max_C | Maximum Saturation in a cross-shore transect of 5-meter range |
| | Saturation_max_L | Maximum Saturation in a long-shore transect of 5-meter range |
| | Saturation_mean_C | Mean Saturation in a cross-shore transect of 5-meter range |
| | Saturation_mean_L | Mean Saturation in a long-shore transect of 5-meter range |
| | Saturation_min_C | Minimum Saturation in a cross-shore transect of 5-meter range |
| | Saturation_min_L | Minimum Saturation in a long-shore transect of 5-meter range |
| | Saturation_SD_C | Saturation standard deviation in a cross-shore transect of 5-meter range |
| | Saturation_SD_L | Saturation standard deviation in a long-shore transect of 5-meter range |
| | Saturation_CV_C | Saturation coefficient of variation in a cross-shore transect of 5-meter range |
| | Saturation_CV_L | Saturation coefficient of variation in a long-shore transect of 5-meter range |
| | Value_max_C | Maximum Value in a cross-shore transect of 5-meter range |
| | Value_max_L | Maximum Value in a long-shore transect of 5-meter range |
| | Value_mean_C | Mean Value in a cross-shore transect of 5-meter range |
| | Value_mean_L | Mean Value in a long-shore transect of 5-meter range |
| | Value_min_C | Minimum Value in a cross-shore transect of 5-meter range |
| | Value_min_L | Minimum Value in a long-shore transect of 5-meter range |
| | Value_SD_C | Value standard deviation in a cross-shore transect of 5-meter range |
| | Value_SD_L | Value standard deviation in a long-shore transect of 5-meter range |
| | Value_CV_C | Value coefficient of variation in a cross-shore transect of 5-meter range |
| | Value_CV_L | Value coefficient of variation in a long-shore transect of 5-meter range |
| | L_max_C | Maximum L in a cross-shore transect of 5-meter range |
| | L_max_L | Maximum L in a long-shore transect of 5-meter range |
| | L_mean_C | Mean L in a cross-shore transect of 5-meter range |
| | L_mean_L | Mean L in a long-shore transect of 5-meter range |
| | L_min_C | Minimum L in a cross-shore transect of 5-meter range |

| | | |
|---|---|---|
| | L_min_L | Minimum L in a long-shore transect of 5-meter range |
| | L_SD_C | L standard deviation in a cross-shore transect of 5-meter range |
| | L_SD_L | L standard deviation in a long-shore transect of 5-meter range |
| | L_CV_C | L coefficient of variation in a cross-shore transect of 5-meter range |
| | L_CV_L | L coefficient of variation in a long-shore transect of 5-meter range |
| | A_max_C | Maximum A in a cross-shore transect of 5-meter range |
| | A_max_L | Maximum A in a long-shore transect of 5-meter range |
| | A_mean_C | Mean A in a cross-shore transect of 5-meter range |
| | A_mean_L | Mean A in a long-shore transect of 5-meter range |
| | A_min_C | Minimum A in a cross-shore transect of 5-meter range |
| | A_min_L | Minimum A in a long-shore transect of 5-meter range |
| | A_SD_C | A standard deviation in a cross-shore transect of 5-meter range |
| | A_SD_L | A standard deviation in a long-shore transect of 5-meter range |
| | A_CV_C | A coefficient of variation in a cross-shore transect of 5-meter range |
| | A_CV_L | A coefficient of variation in a long-shore transect of 5-meter range |
| | B_max_C | Maximum B in a cross-shore transect of 5-meter range |
| | B_max_L | Maximum B in a long-shore transect of 5-meter range |
| | B_mean_C | Mean B in a cross-shore transect of 5-meter range |
| | B_mean_L | Mean B in a long-shore transect of 5-meter range |
| | B_min_C | Minimum B in a cross-shore transect of 5-meter range |
| | B_min_L | Minimum B in a long-shore transect of 5-meter range |
| | B_SD_C | B standard deviation in a cross-shore transect of 5-meter range |
| | B_SD_L | B standard deviation in a long-shore transect of 5-meter range |
| | B_CV_C | B coefficient of variation in a cross-shore transect of 5-meter range |
| | B_CV_L | B coefficient of variation in a long-shore transect of 5-meter range |
| | R_max_C | Maximum R in a cross-shore transect of 5-meter ranRe |
| | R_max_L | Maximum R in a lonR-shore transect of 5-meter ranRe |
| | R_mean_C | Mean R in a cross-shore transect of 5-meter ranRe |
| | R_mean_L | Mean R in a lonR-shore transect of 5-meter ranRe |
| | R_min_C | Minimum R in a cross-shore transect of 5-meter ranRe |
| | R_min_L | Minimum R in a lonR-shore transect of 5-meter ranRe |
| | R_SD_C | R standard deviation in a cross-shore transect of 5-meter ranRe |
| | R_SD_L | R standard deviation in a lonR-shore transect of 5-meter ranRe |
| | R_CV_C | R coefficient of variation in a cross-shore transect of 5-meter ranRe |
| | R_CV_L | R coefficient of variation in a lonR-shore transect of 5-meter ranRe |
| | G_max_C | Maximum G in a cross-shore transect of 5-meter range |
| | G_max_L | Maximum G in a long-shore transect of 5-meter range |
| | G_mean_C | Mean G in a cross-shore transect of 5-meter range |
| | G_mean_L | Mean G in a long-shore transect of 5-meter range |
| | G_min_C | Minimum G in a cross-shore transect of 5-meter range |
| | G_min_L | Minimum G in a long-shore transect of 5-meter range |
| | G_SD_C | G standard deviation in a cross-shore transect of 5-meter range |
| | G_SD_L | G standard deviation in a long-shore transect of 5-meter range |
| | G_CV_C | G coefficient of variation in a cross-shore transect of 5-meter range |
| | G_CV_L | G coefficient of variation in a long-shore transect of 5-meter range |
| | B_max_C | Maximum B in a cross-shore transect of 5-meter range |
| | B_max_L | Maximum B in a long-shore transect of 5-meter range |
| | B_mean_C | Mean B in a cross-shore transect of 5-meter range |
| | B_mean_L | Mean B in a long-shore transect of 5-meter range |
| | B_min_C | Minimum B in a cross-shore transect of 5-meter range |
| | B_min_L | Minimum B in a long-shore transect of 5-meter range |
| | B_SD_C | B standard deviation in a cross-shore transect of 5-meter range |
| | B_SD_L | B standard deviation in a long-shore transect of 5-meter range |
| | B_CV_C | B coefficient of variation in a cross-shore transect of 5-meter range |
| | B_CV_L | B coefficient of variation in a long-shore transect of 5-meter range |
| | BGI_max_C | Maximum BGI in a cross-shore transect of 5-meter range |
| | BGI_max_L | Maximum BGI in a long-shore transect of 5-meter range |

| | | |
|---|---|---|
| | BGI_mean_C | Mean BGI in a cross-shore transect of 5-meter range |
| | BGI_mean_L | Mean BGI in a long-shore transect of 5-meter range |
| | BGI_min_C | Minimum BGI in a cross-shore transect of 5-meter range |
| | BGI_min_L | Minimum BGI in a long-shore transect of 5-meter range |
| | BGI_SD_C | BGI standard deviation in a cross-shore transect of 5-meter range |
| | BGI_SD_L | BGI standard deviation in a long-shore transect of 5-meter range |
| | BGI_CV_C | BGI coefficient of variation in a cross-shore transect of 5-meter range |
| | BGI_CV_L | BGI coefficient of variation in a long-shore transect of 5-meter range |
| | Green_max_C | Maximum Green in a cross-shore transect of 5-meter range |
| | Green_max_L | Maximum Green in a long-shore transect of 5-meter range |
| | Green_mean_C | Mean Green in a cross-shore transect of 5-meter range |
| | Green_mean_L | Mean Green in a long-shore transect of 5-meter range |
| | Green_min_C | Minimum Green in a cross-shore transect of 5-meter range |
| | Green_min_L | Minimum Green in a long-shore transect of 5-meter range |
| | Green_SD_C | Green standard deviation in a cross-shore transect of 5-meter range |
| | Green_SD_L | Green standard deviation in a long-shore transect of 5-meter range |
| | Green_CV_C | Green coefficient of variation in a cross-shore transect of 5-meter range |
| | Green_CV_L | Green coefficient of variation in a long-shore transect of 5-meter range |
| | NPCI_max_C | Maximum NPCI in a cross-shore transect of 5-meter range |
| | NPCI_max_L | Maximum NPCI in a long-shore transect of 5-meter range |
| | NPCI_mean_C | Mean NPCI in a cross-shore transect of 5-meter range |
| | NPCI_mean_L | Mean NPCI in a long-shore transect of 5-meter range |
| | NPCI_min_C | Minimum NPCI in a cross-shore transect of 5-meter range |
| | NPCI_min_L | Minimum NPCI in a long-shore transect of 5-meter range |
| | NPCI_SD_C | NPCI standard deviation in a cross-shore transect of 5-meter range |
| | NPCI_SD_L | NPCI standard deviation in a long-shore transect of 5-meter range |
| | NPCI_CV_C | NPCI coefficient of variation in a cross-shore transect of 5-meter range |
| | NPCI_CV_L | NPCI coefficient of variation in a long-shore transect of 5-meter range |
| | ExB_max_C | Excess Blue index maximum within a crosshore transect of 5-meter range |
| | ExB_max_L | Excess Blue index maximum within a longshore transect of 5-meter range |
| | ExB_mean_C | Excess Blue index mean within a crosshore transect of 5-meter range |
| | ExB_mean_L | Excess Blue index mean within a longshore transect of 5-meter range |
| | ExB_min_C | Excess Blue index minimum within a crosshore transect of 5-meter range |
| | ExB_min_L | Excess Blue index minimum within a longshore transect of 5-meter range |
| | ExB_SD_C | Excess Blue index standard deviation within a crosshore transect of 5-meter range |
| | ExB_SD_L | Excess Blue index standard deviation a longshore transect of 5-meter range |
| | ExB_CV_C | Excess Blue index coefficient of variation within a crosshore transect of 5-meter range |
| | ExB_CV_L | Excess Blue index coefficient of variation within a longshore transect of 5-meter range |
| | ExG_max_C | Maximum ExG in a cross-shore transect of 5-meter range |
| | ExG_max_L | Maximum ExG in a long-shore transect of 5-meter range |
| | ExG_mean_C | Mean ExG in a cross-shore transect of 5-meter range |
| | ExG_mean_L | Mean ExG in a long-shore transect of 5-meter range |
| | ExG_min_C | Minimum ExG in a cross-shore transect of 5-meter range |
| | ExG_min_L | Minimum ExG in a long-shore transect of 5-meter range |
| | ExG_SD_C | ExG standard deviation in a cross-shore transect of 5-meter range |
| | ExG_SD_L | ExG standard deviation in a long-shore transect of 5-meter range |
| | ExG_CV_C | ExG coefficient of variation in a cross-shore transect of 5-meter range |
| | ExG_CV_L | ExG coefficient of variation in a long-shore transect of 5-meter range |
| | ExR_max_C | Maximum ExR in a cross-shore transect of 5-meter range |
| | ExR_max_L | Maximum ExR in a long-shore transect of 5-meter range |
| | ExR_mean_C | Mean ExR in a cross-shore transect of 5-meter range |
| | ExR_mean_L | Mean ExR in a long-shore transect of 5-meter range |
| | ExR_min_C | Minimum ExR in a cross-shore transect of 5-meter range |
| | ExR_min_L | Minimum ExR in a long-shore transect of 5-meter range |

| | | |
|---|---|---|
| | ExR_SD_C | ExR standard deviation in a cross-shore transect of 5-meter range |
| | ExR_SD_L | ExR standard deviation in a long-shore transect of 5-meter range |
| | ExR_CV_C | ExR coefficient of variation in a cross-shore transect of 5-meter range |
| | ExR_CV_L | ExR coefficient of variation in a long-shore transect of 5-meter range |
| | GLA_max_C | Maximum GLA in a cross-shore transect of 5-meter range |
| | GLA_max_L | Maximum GLA in a long-shore transect of 5-meter range |
| | GLA_mean_C | Mean GLA in a cross-shore transect of 5-meter range |
| | GLA_mean_L | Mean GLA in a long-shore transect of 5-meter range |
| | GLA_min_C | Minimum GLA in a cross-shore transect of 5-meter range |
| | GLA_min_L | Minimum GLA in a long-shore transect of 5-meter range |
| | GLA_SD_C | GLA standard deviation in a cross-shore transect of 5-meter range |
| | GLA_SD_L | GLA standard deviation in a long-shore transect of 5-meter range |
| | GLA_CV_C | GLA coefficient of variation in a cross-shore transect of 5-meter range |
| | GLA_CV_L | GLA coefficient of variation in a long-shore transect of 5-meter range |
| | mGRVI_max_C | Maximum mGRVI in a cross-shore transect of 5-meter range |
| | mGRVI_max_L | Maximum mGRVI in a long-shore transect of 5-meter range |
| | mGRVI_mean_C | Mean mGRVI in a cross-shore transect of 5-meter range |
| | mGRVI_mean_L | Mean mGRVI in a long-shore transect of 5-meter range |
| | mGRVI_min_C | Minimum mGRVI in a cross-shore transect of 5-meter range |
| | mGRVI_min_L | Minimum mGRVI in a long-shore transect of 5-meter range |
| | mGRVI_SD_C | mGRVI standard deviation in a cross-shore transect of 5-meter range |
| | mGRVI_SD_L | mGRVI standard deviation in a long-shore transect of 5-meter range |
| | mGRVI_CV_C | mGRVI coefficient of variation in a cross-shore transect of 5-meter range |
| | mGRVI_CV_L | mGRVI coefficient of variation in a long-shore transect of 5-meter range |
| | NGRVI_max_C | Maximum NGRVI in a cross-shore transect of 5-meter range |
| | NGRVI_max_L | Maximum NGRVI in a long-shore transect of 5-meter range |
| | NGRVI_mean_C | Mean NGRVI in a cross-shore transect of 5-meter range |
| | NGRVI_mean_L | Mean NGRVI in a long-shore transect of 5-meter range |
| | NGRVI_min_C | Minimum NGRVI in a cross-shore transect of 5-meter range |
| | NGRVI_min_L | Minimum NGRVI in a long-shore transect of 5-meter range |
| | NGRVI_SD_C | NGRVI standard deviation in a cross-shore transect of 5-meter range |
| | NGRVI_SD_L | NGRVI standard deviation in a long-shore transect of 5-meter range |
| | NGRVI_CV_C | NGRVI coefficient of variation in a cross-shore transect of 5-meter range |
| | NGRVI_CV_L | NGRVI coefficient of variation in a long-shore transect of 5-meter range |
| | RGBVI_max_C | Maximum RGBVI in a cross-shore transect of 5-meter range |
| | RGBVI_max_L | Maximum RGBVI in a long-shore transect of 5-meter range |
| | RGBVI_mean_C | Mean RGBVI in a cross-shore transect of 5-meter range |
| | RGBVI_mean_L | Mean RGBVI in a long-shore transect of 5-meter range |
| | RGBVI_min_C | Minimum RGBVI in a cross-shore transect of 5-meter range |
| | RGBVI_min_L | Minimum RGBVI in a long-shore transect of 5-meter range |
| | RGBVI_SD_C | RGBVI standard deviation in a cross-shore transect of 5-meter range |
| | RGBVI_SD_L | RGBVI standard deviation in a long-shore transect of 5-meter range |
| | RGBVI_CV_C | RGBVI coefficient of variation in a cross-shore transect of 5-meter range |
| | RGBVI_CV_L | RGBVI coefficient of variation in a long-shore transect of 5-meter range |
| | VARI_max_C | Maximum VARI ( in a cross-shore transect of 5-meter range |
| | VARI_max_L | Maximum VARI in a long-shore transect of 5-meter range |
| | VARI_mean_C | Mean VARI in a cross-shore transect of 5-meter range |
| | VARI_mean_L | Mean VARI in a long-shore transect of 5-meter range |
| | VARI_min_C | Minimum VARI in a cross-shore transect of 5-meter range |
| | VARI_min_L | Minimum VARI in a long-shore transect of 5-meter range |
| | VARI_SD_C | VARI standard deviation in a cross-shore transect of 5-meter range |
| | VARI_SD_L | VARI standard deviation in a long-shore transect of 5-meter range |
| | VARI_CV_C | VARI coefficient of variation in a cross-shore transect of 5-meter range |
| | VARI_CV_L | VARI coefficient of variation in a long-shore transect of 5-meter range |
| | WaterIndex_max_C | Maximum Water Index in a cross-shore transect of 5-meter range |
| | WaterIndex_max_L | Maximum Water Index in a long-shore transect of 5-meter range |
| | WaterIndex_mean_C | Mean Water Index in a cross-shore transect of 5-meter range |

| | | | | |
|---|---|---|---|---|
| | | WaterIndex_mean_L | Mean Water Index in a long-shore transect of 5-meter range | |
| | | WaterIndex_min_C | Minmum Water Index in a cross-shore transect of 5-meter range | |
| | | WaterIndex_min_L | Mimum Water Index in a long-shore transect of 5-meter range | |
| | | WaterIndex_SD_C | Water Index standard deviation in a cross-shore transect of 5-meter range | |
| | | WaterIndex_SD_L | Water Index standard deviation in a long-shore transect of 5-meter range | |
| | | WaterIndex_CV_C | Water Index coefficient of variation in a cross-shore transect of 5-meter range | |
| | | WaterIndex_CV_L | Water Index coefficient of variation in a long-shore transect of 5-meter range | |
| NIR-based | Colorspace | NIR | | |
| | Reflectance ratio NIR | EVI2 | Enhanced Vegetation Index 2 2.5 * (NIR - R) / (NIR + (2.4 * R) + 1) | Jiang et al. (2007) |
| | | GNDVI | Green Normalizes Difference Vegetation Index (NIR - G) / (NIR + G) | Gitelson and Merzlyak (1996) |
| | | MSAVi2 | Modified Soil Adjusted Vegetation Index 2(2* NIR + 1 - sqrt((2*NIR+1)$^2$-8*(NIR-R)/2/ | Qi et al. (1994) |
| | | NDVI | Normalizes Difference Vegetation Index (NIR - R) / (NIR + R) | Rouse Jr et al. (1973) |
| | | NDWI | Normalized difference water index (G-NIR)/(G+NIR) | McFeeters (1996) |
| | | SR | Simple Ratio (NIR/R) | Birth and McVey (1968) |
| | | BI | Brightness index sqrt(($R^2$ + $G^2$)/2) | Escadafal et al. (1989) |
| | | CI | Coloration Index (G - NIR) / (G + NIR) | Mathieu et al. (1998) |
| | | DVI | Difference Vegetation Index NIR-R | Richardsons and Wiegand (1977) |
| | | GRg | Green Ratio Vegetation Index NIR / G | Sripada et al. (2006) |
| | | MCARI1 | Modified Chlorophyll Absorption in Reflectance Index 1 1.2 *( 2.5 *(NIR -R) - 1.3 * (N-G) | Haboudane et al. (2004) |
| | | OSAVI | Optimized Soil Adjusted Vegetation Index 1.16 * ((NIR - R) / (NIR + R + 0.16)) | Rondeaux et al. (1996) |
| | | PSSRb | Pigment Specific Simple Ratio (Chlorophyll b) NIR / R | Blackburn (1998) |
| | | Rre | Reflectance at the inflexion point (R + NIR) / 2 | Cho and Skidmore (2006) |
| | | SAVI | Soil Adjusted Vegetation Index (NIR-R)/(NIR+R+1)*1+L | Huete (1988) |
| | Neighbourhood NIR-based | NIR_CV | NIR coefficient of variation within a 5-meter diameter area | |
| | | NIR_max | Maximum NIR within a 5-meter diameter area | |
| | | NIR_mean | Mean NIR within a 5-meter diameter area | |
| | | NIR_min | Minimum NIR within a 5-meter diameter area | |
| | | NIR_SD | NIR standard deviation within a 5-meter diameter area | |
| | | EVI2_CV | EVI2 coefficient of variation within a 5-meter diameter area | |
| | | EVI2_max | Maximum EVI2 within a 5-meter diameter area | |
| | | EVI2_mean | Mean EVI2 within a 5-meter diameter area | |
| | | EVI2_min | Minimum EVI2 within a 5-meter diameter area | |
| | | EVI2_SD | EVI2 standard deviation within a 5-meter diameter area | |
| | | GNDVI_CV | GNDVI coefficient of variation within a 5-meter diameter area | |
| | | GNDVI_max | Maximum GNDVI within a 5-meter diameter area | |
| | | GNDVI_mean | Mean GNDVI within a 5-meter diameter area | |
| | | GNDVI_min | Minimum GNDVI within a 5-meter diameter area | |
| | | GNDVI_SD | GNDVI standard deviation within a 5-meter diameter area | |
| | | NDVI_CV | NDVI coefficient of variation within a 5-meter diameter area | |
| | | NDVI_max | Maximum NDVI within a 5-meter diameter area | |
| | | NDVI_mean | Mean NDVI within a 5-meter diameter area | |
| | | NDVI_min | Minimum NDVI within a 5-meter diameter area | |
| | | NDVI_SD | NDVI standard deviation within a 5-meter diameter area | |
| | | NDWI_CV | NDWI coefficient of variation within a 5-meter diameter area | |
| | | NDWI_max | Maximum NDWI within a 5-meter diameter area | |
| | | NDWI_mean | Mean NDWI within a 5-meter diameter area | |
| | | NDWI_min | Minimum NDWI within a 5-meter diameter area | |
| | | NDWI_SD | NDWI standard deviation within a 5-meter diameter area | |
| | | SR_CV | SR coefficient of variation within a 5-meter diameter area | |
| | | SR_max | Maximum SR within a 5-meter diameter area | |

| | | |
|---|---|---|
| | SR_mean | Mean SR within a 5-meter diameter area |
| | SR_min | Minimum SR within a 5-meter diameter area |
| | SR_SD | SR standard deviation within a 5-meter diameter area |
| | BI_CV | BI coefficient of variation within a 5-meter diameter area |
| | BI_max | Maximum BI within a 5-meter diameter area |
| | BI_mean | Mean BI within a 5-meter diameter area |
| | BI_min | Minimum BI within a 5-meter diameter area |
| | BI_SD | BI standard deviation within a 5-meter diameter area |
| | CI_CV | CI coefficient of variation within a 5-meter diameter area |
| | CI_max | Maximum CI within a 5-meter diameter area |
| | CI_mean | Mean CI within a 5-meter diameter area |
| | CI_min | Minimum CI within a 5-meter diameter area |
| | CI_SD | CI standard deviation within a 5-meter diameter area |
| | DVI_CV | DVI coefficient of variation within a 5-meter diameter area |
| | DVI_max | Maximum DVI within a 5-meter diameter area |
| | DVI_mean | Mean DVI within a 5-meter diameter area |
| | DVI_min | Minimum DVI within a 5-meter diameter area |
| | DVI_SD | DVI standard deviation within a 5-meter diameter area |
| | GRg_CV | GRg coefficient of variation within a 5-meter diameter area |
| | GRg_max | Maximum GRg within a 5-meter diameter area |
| | GRg_mean | Mean GRg within a 5-meter diameter area |
| | GRg_min | Minimum GRg within a 5-meter diameter area |
| | GRg_SD | GRg standard deviation within a 5-meter diameter area |
| | MCARI1_CV | MCARI1 coefficient of variation within a 5-meter diameter area |
| | MCARI1_max | Maximum MCARI1 within a 5-meter diameter area |
| | MCARI1_mean | Mean MCARI1 within a 5-meter diameter area |
| | MCARI1_min | Minimum MCARI1 within a 5-meter diameter area |
| | MCARI1_SD | MCARI1 standard deviation within a 5-meter diameter area |
| | OSAVI_CV | OSAVI coefficient of variation within a 5-meter diameter area |
| | OSAVI_max | Maximum OSAVI within a 5-meter diameter area |
| | OSAVI_mean | Mean OSAVI within a 5-meter diameter area |
| | OSAVI_min | Minimum OSAVI within a 5-meter diameter area |
| | OSAVI_SD | OSAVI standard deviation within a 5-meter diameter area |
| | PSSRb_CV | PSSRb coefficient of variation within a 5-meter diameter area |
| | PSSRb_max | Maximum PSSRb within a 5-meter diameter area |
| | PSSRb_mean | Mean PSSRb within a 5-meter diameter area |
| | PSSRb_min | Minimum PSSRb within a 5-meter diameter area |
| | PSSRb_SD | PSSRb standard deviation within a 5-meter diameter area |
| | Rre_CV | Rre coefficient of variation within a 5-meter diameter area |
| | Rre_max | Maximum Rre within a 5-meter diameter area |
| | Rre_mean | Mean Rre within a 5-meter diameter area |
| | Rre_min | Minimum Rre within a 5-meter diameter area |
| | Rre_SD | Rre standard deviation within a 5-meter diameter area |
| | SAVI_CV | SAVI coefficient of variation within a 5-meter diameter area |
| | SAVI_max | Maximum SAVI within a 5-meter diameter area |
| | SAVI_mean | Mean SAVI within a 5-meter diameter area |
| | SAVI_min | Minimum SAVI within a 5-meter diameter area |
| | SAVI_SD | SAVI standard deviation within a 5-meter diameter area |
| Transect NIR-based | NIR_max_C | Maximum NIR in a cross-shore transect of 5-meter range |
| | NIR_max_L | Maximum NIR in a long-shore transect of 5-meter range |
| | NIR_mean_C | Mean NIR in a cross-shore transect of 5-meter range |
| | NIR_mean_L | Mean NIR in a long-shore transect of 5-meter range |
| | NIR_min_C | Minimum NIR in a cross-shore transect of 5-meter range |
| | NIR_min_L | Minimum NIR in a long-shore transect of 5-meter range |
| | NIR_SD_C | NIR standard deviation in a cross-shore transect of 5-meter range |
| | NIR_SD_L | NIR standard deviation in a long-shore transect of 5-meter range |
| | NIR_CV_C | NIR coefficient of variation in a cross-shore transect of 5-meter range |

| | | |
|---|---|---|
| | NIR_CV_L | NIR coefficient of variation in a long-shore transect of 5-meter range |
| | EVI2_max_C | Maximum EVI2 in a cross-shore transect of 5-meter range |
| | EVI2_max_L | Maximum EVI2 in a long-shore transect of 5-meter range |
| | EVI2_mean_C | Mean EVI2 in a cross-shore transect of 5-meter range |
| | EVI2_mean_L | Mean EVI2 in a long-shore transect of 5-meter range |
| | EVI2_min_C | Minimum EVI2 in a cross-shore transect of 5-meter range |
| | EVI2_min_L | Minimum EVI2 in a long-shore transect of 5-meter range |
| | EVI2_SD_C | EVI2 standard deviation in a cross-shore transect of 5-meter range |
| | EVI2_SD_L | EVI2 standard deviation in a long-shore transect of 5-meter range |
| | EVI2_CV_C | EVI2 coefficient of variation in a cross-shore transect of 5-meter range |
| | EVI2_CV_L | EVI2 coefficient of variation in a long-shore transect of 5-meter range |
| | GNDVI_max_C | Maximum GNDVI in a cross-shore transect of 5-meter range |
| | GNDVI_max_L | Maximum GNDVI in a long-shore transect of 5-meter range |
| | GNDVI_mean_C | Mean GNDVI in a cross-shore transect of 5-meter range |
| | GNDVI_mean_L | Mean GNDVI in a long-shore transect of 5-meter range |
| | GNDVI_min_C | Minimum GNDVI in a cross-shore transect of 5-meter range |
| | GNDVI_min_L | Minimum GNDVI in a long-shore transect of 5-meter range |
| | GNDVI_SD_C | GNDVI standard deviation in a cross-shore transect of 5-meter range |
| | GNDVI_SD_L | GNDVI standard deviation in a long-shore transect of 5-meter range |
| | GNDVI_CV_C | GNDVI coefficient of variation in a cross-shore transect of 5-meter range |
| | GNDVI_CV_L | GNDVI coefficient of variation in a long-shore transect of 5-meter range |
| | MSAVI2_max_C | Maximum MSAVI2 in a cross-shore transect of 5-meter range |
| | MSAVI2_max_L | Maximum MSAVI2 in a long-shore transect of 5-meter range |
| | MSAVI2_mean_C | Mean MSAVI2 in a cross-shore transect of 5-meter range |
| | MSAVI2_mean_L | Mean MSAVI2 in a long-shore transect of 5-meter range |
| | MSAVI2_min_C | Minimum MSAVI2 in a cross-shore transect of 5-meter range |
| | MSAVI2_min_L | Minimum MSAVI2 in a long-shore transect of 5-meter range |
| | MSAVI2_SD_C | MSAVI2 standard deviation in a cross-shore transect of 5-meter range |
| | MSAVI2_SD_L | MSAVI2 standard deviation in a long-shore transect of 5-meter range |
| | MSAVI2_CV_C | MSAVI2 coefficient of variation in a cross-shore transect of 5-meter range |
| | MSAVI2_CV_L | MSAVI2 coefficient of variation in a long-shore transect of 5-meter range |
| | NDVI_max_C | Maximum NDVI in a cross-shore transect of 5-meter range |
| | NDVI_max_L | Maximum NDVI in a long-shore transect of 5-meter range |
| | NDVI_mean_C | Mean NDVI in a cross-shore transect of 5-meter range |
| | NDVI_mean_L | Mean NDVI in a long-shore transect of 5-meter range |
| | NDVI_min_C | Minimum NDVI in a cross-shore transect of 5-meter range |
| | NDVI_min_L | Minimum NDVI in a long-shore transect of 5-meter range |
| | NDVI_SD_C | NDVI standard deviation in a cross-shore transect of 5-meter range |
| | NDVI_SD_L | NDVI standard deviation in a long-shore transect of 5-meter range |
| | NDVI_CV_C | NDVI coefficient of variation in a cross-shore transect of 5-meter range |
| | NDVI_CV_L | NDVI coefficient of variation in a long-shore transect of 5-meter range |
| | NDWI_max_C | Maximum NDWI in a cross-shore transect of 5-meter range |
| | NDWI_max_L | Maximum NDWI in a long-shore transect of 5-meter range |
| | NDWI_mean_C | Mean NDWI in a cross-shore transect of 5-meter range |
| | NDWI_mean_L | Mean NDWI in a long-shore transect of 5-meter range |
| | NDWI_min_C | Minimum NDWI in a cross-shore transect of 5-meter range |
| | NDWI_min_L | Minimum NDWI in a long-shore transect of 5-meter range |
| | NDWI_SD_C | NDWI standard deviation in a cross-shore transect of 5-meter range |
| | NDWI_SD_L | NDWI standard deviation in a long-shore transect of 5-meter range |
| | NDWI_CV_C | NDWI coefficient of variation in a cross-shore transect of 5-meter range |
| | NDWI_CV_L | NDWI coefficient of variation in a long-shore transect of 5-meter range |
| | SR_max_C | Maximum SR in a cross-shore transect of 5-meter range |
| | SR_max_L | Maximum SR in a long-shore transect of 5-meter range |
| | SR_mean_C | Mean SR in a cross-shore transect of 5-meter range |
| | SR_mean_L | Mean SR in a long-shore transect of 5-meter range |
| | SR_min_C | Minimum SR in a cross-shore transect of 5-meter range |
| | SR_min_L | Minimum SR in a long-shore transect of 5-meter range |

| | | |
|---|---|---|
| | SR_SD_C | SR standard deviation in a cross-shore transect of 5-meter range |
| | SR_SD_L | SR standard deviation in a long-shore transect of 5-meter range |
| | SR_CV_C | SR coefficient of variation in a cross-shore transect of 5-meter range |
| | SR_CV_L | SR coefficient of variation in a long-shore transect of 5-meter range |
| | BI_max_C | Maximum BI in a cross-shore transect of 5-meter range |
| | BI_max_L | Maximum BI in a long-shore transect of 5-meter range |
| | BI_mean_C | Mean BI in a cross-shore transect of 5-meter range |
| | BI_mean_L | Mean BI in a long-shore transect of 5-meter range |
| | BI_min_C | Minimum BI in a cross-shore transect of 5-meter range |
| | BI_min_L | Minimum BI in a long-shore transect of 5-meter range |
| | BI_SD_C | BI standard deviation in a cross-shore transect of 5-meter range |
| | BI_SD_L | BI standard deviation in a long-shore transect of 5-meter range |
| | BI_CV_C | BI coefficient of variation in a cross-shore transect of 5-meter range |
| | BI_CV_L | BI coefficient of variation in a long-shore transect of 5-meter range |
| | CI_max_C | Maximum CI in a cross-shore transect of 5-meter range |
| | CI_max_L | Maximum CI in a long-shore transect of 5-meter range |
| | CI_mean_C | Mean CI in a cross-shore transect of 5-meter range |
| | CI_mean_L | Mean CI in a long-shore transect of 5-meter range |
| | CI_min_C | Minimum CI in a cross-shore transect of 5-meter range |
| | CI_min_L | Minimum CI in a long-shore transect of 5-meter range |
| | CI_SD_C | CI standard deviation in a cross-shore transect of 5-meter range |
| | CI_SD_L | CI standard deviation in a long-shore transect of 5-meter range |
| | CI_CV_C | CI coefficient of variation in a cross-shore transect of 5-meter range |
| | CI_CV_L | CI coefficient of variation in a long-shore transect of 5-meter range |
| | DVI_max_C | Maximum DVI in a cross-shore transect of 5-meter range |
| | DVI_max_L | Maximum DVI in a long-shore transect of 5-meter range |
| | DVI_mean_C | Mean DVI in a cross-shore transect of 5-meter range |
| | DVI_mean_L | Mean DVI in a long-shore transect of 5-meter range |
| | DVI_min_C | Minimum DVI in a cross-shore transect of 5-meter range |
| | DVI_min_L | Minimum DVI in a long-shore transect of 5-meter range |
| | DVI_SD_C | DVI standard deviation in a cross-shore transect of 5-meter range |
| | DVI_SD_L | DVI standard deviation in a long-shore transect of 5-meter range |
| | DVI_CV_C | DVI coefficient of variation in a cross-shore transect of 5-meter range |
| | DVI_CV_L | DVI coefficient of variation in a long-shore transect of 5-meter range |
| | GRg_max_C | Maximum GRg in a cross-shore transect of 5-meter range |
| | GRg_max_L | Maximum GRg in a long-shore transect of 5-meter range |
| | GRg_mean_C | Mean GRg in a cross-shore transect of 5-meter range |
| | GRg_mean_L | Mean GRg in a long-shore transect of 5-meter range |
| | GRg_min_C | Minimum GRg in a cross-shore transect of 5-meter range |
| | GRg_min_L | Minimum GRg in a long-shore transect of 5-meter range |
| | GRg_SD_C | GRg standard deviation in a cross-shore transect of 5-meter range |
| | GRg_SD_L | GRg standard deviation in a long-shore transect of 5-meter range |
| | GRg_CV_C | GRg coefficient of variation in a cross-shore transect of 5-meter range |
| | GRg_CV_L | GRg coefficient of variation in a long-shore transect of 5-meter range |
| | MCARI1_max_C | Maximum MCARI1 in a cross-shore transect of 5-meter range |
| | MCARI1_max_L | Maximum MCARI1 in a long-shore transect of 5-meter range |
| | MCARI1_mean_C | Mean MCARI1 in a cross-shore transect of 5-meter range |
| | MCARI1_mean_L | Mean MCARI1 in a long-shore transect of 5-meter range |
| | MCARI1_min_C | Minimum MCARI1 in a cross-shore transect of 5-meter range |
| | MCARI1_min_L | Minimum MCARI1 in a long-shore transect of 5-meter range |
| | MCARI1_SD_C | MCARI1 standard deviation in a cross-shore transect of 5-meter range |
| | MCARI1_SD_L | MCARI1 standard deviation in a long-shore transect of 5-meter range |
| | MCARI1_CV_C | MCARI1 coefficient of variation in a cross-shore transect of 5-meter range |
| | MCARI1_CV_L | MCARI1 coefficient of variation in a long-shore transect of 5-meter range |
| | OSAVI_max_C | Maximum OSAVI in a cross-shore transect of 5-meter range |
| | OSAVI_max_L | Maximum OSAVI in a long-shore transect of 5-meter range |
| | OSAVI_mean_C | Mean OSAVI in a cross-shore transect of 5-meter range |

| | | | | |
|---|---|---|---|---|
| | | OSAVI_mean_L | Mean OSAVI in a long-shore transect of 5-meter range | |
| | | OSAVI_min_C | Minimum OSAVI in a cross-shore transect of 5-meter range | |
| | | OSAVI_min_L | Minimum OSAVI in a long-shore transect of 5-meter range | |
| | | OSAVI_SD_C | OSAVI standard deviation in a cross-shore transect of 5-meter range | |
| | | OSAVI_SD_L | OSAVI standard deviation in a long-shore transect of 5-meter range | |
| | | OSAVI_CV_C | OSAVI coefficient of variation in a cross-shore transect of 5-meter range | |
| | | OSAVI_CV_L | OSAVI coefficient of variation in a long-shore transect of 5-meter range | |
| | | PSSRb_max_C | Maximum PSSRb in a cross-shore transect of 5-meter range | |
| | | PSSRb_max_L | Maximum PSSRb in a long-shore transect of 5-meter range | |
| | | PSSRb_mean_C | Mean PSSRb in a cross-shore transect of 5-meter range | |
| | | PSSRb_mean_L | Mean PSSRb in a long-shore transect of 5-meter range | |
| | | PSSRb_min_C | Minimum PSSRb in a cross-shore transect of 5-meter range | |
| | | PSSRb_min_L | Minimum PSSRb in a long-shore transect of 5-meter range | |
| | | PSSRb_SD_C | PSSRb standard deviation in a cross-shore transect of 5-meter range | |
| | | PSSRb_SD_L | PSSRb standard deviation in a long-shore transect of 5-meter range | |
| | | PSSRb_CV_C | PSSRb coefficient of variation in a cross-shore transect of 5-meter range | |
| | | PSSRb_CV_L | PSSRb coefficient of variation in a long-shore transect of 5-meter range | |
| | | Rre_max_C | Maximum Rre in a cross-shore transect of 5-meter range | |
| | | Rre_max_L | Maximum Rre in a long-shore transect of 5-meter range | |
| | | Rre_mean_C | Mean Rre in a cross-shore transect of 5-meter range | |
| | | Rre_mean_L | Mean Rre in a long-shore transect of 5-meter range | |
| | | Rre_min_C | Minimum Rre in a cross-shore transect of 5-meter range | |
| | | Rre_min_L | Minimum Rre in a long-shore transect of 5-meter range | |
| | | Rre_SD_C | Rre standard deviation in a cross-shore transect of 5-meter range | |
| | | Rre_SD_L | Rre standard deviation in a long-shore transect of 5-meter range | |
| | | Rre_CV_C | Rre coefficient of variation in a cross-shore transect of 5-meter range | |
| | | Rre_CV_L | Rre coefficient of variation in a long-shore transect of 5-meter range | |
| | | SAVI_max_C | Maximum SAVI in a cross-shore transect of 5-meter range | |
| | | SAVI_max_L | Maximum SAVI in a long-shore transect of 5-meter range | |
| | | SAVI_mean_C | Mean SAVI in a cross-shore transect of 5-meter range | |
| | | SAVI_mean_L | Mean SAVI in a long-shore transect of 5-meter range | |
| | | SAVI_min_C | Minimum SAVI in a cross-shore transect of 5-meter range | |
| | | SAVI_min_L | Minimum SAVI in a long-shore transect of 5-meter range | |
| | | SAVI_SD_C | SAVI standard deviation in a cross-shore transect of 5-meter range | |
| | | SAVI_SD_L | SAVI standard deviation in a long-shore transect of 5-meter range | |
| | | SAVI_CV_C | SAVI coefficient of variation in a cross-shore transect of 5-meter range | |
| | | SAVI_CV_L | SAVI coefficient of variation in a long-shore transect of 5-meter range | |
| Elevation | | DTM | Elevation above sea-level (in m) derived from a DTM | |
| Geomorphology | Distance | Distance | Distance from the nearest coastline | |
| | | Relative distance | Distance / Width of the beach | Athanasiou et al. (2024) |
| | Neighbourhood Elevation | DTM_CV | Elevation coefficient of variation within a 5-meter diameter area | |
| | | DTM_max | Maximum Elevation within a 5-meter diameter area | |
| | | DTM_mean | Mean Elevation within a 5-meter diameter area | |
| | | DTM_min | Minimum Elevation within a 5-meter diameter area | |
| | | DTM_SD | Elevation standard deviation within a 5-meter diameter area | |
| | Transect Elevation | DTM_max_C | Maximum elevation in a cross-shore transect of 5-meter range | |
| | | DTM_max_L | Maximum elevation in a long-shore transect of 5-meter range | |
| | | DTM_mean_C | Mean elevation in a cross-shore transect of 5-meter range | |
| | | DTM_mean_L | Mean elevation in a long-shore transect of 5-meter range | |
| | | DTM_min_C | Minimum elevation in a cross-shore transect of 5-meter range | |
| | | DTM_min_L | Minimum elevation in a long-shore transect of 5-meter range | |
| | | DTM_SD_C | Elevation standard deviation in a cross-shore transect of 5-meter range | |
| | | DTM_SD_L | Elevation standard deviation in a long-shore transect of 5-meter range | |
| | | DTM_CV_C | Elevation coefficient of variation in a cross-shore transect of 5-meter range | |
| | | DTM_CV_L | Elevation coefficient of variation in a long-shore transect of 5-meter range | |

| | | | |
|---|---|---|---|
| Texture | GLCM_G_mean | GLCM mean computed from the Green band | Haralick et al. (1973) |
| | GLCM_G_variance | GLCM variance computed from the Green band | |
| | GLCM_G_homogeneity | GLCM homogeneity computed from the Green band | |
| | GLCM_G_contrast | GLCM contrast computed from the Green band | |
| | GLCM_G_dissimilarity | GLCM dissimilarity computed from the Green band | |
| | GLCM_G_entropy | GLCM entropy computed from the Green band | |
| | GLCM_G sm | GLCM second moment (angular second moment) computed from the Green band | |
| | GLCM_G_correlation | GLCM correlation computed from the Green band | |
| | GLCM_E_mean | GLCM mean computed from the elevation | |
| | GLCM_E_variance | GLCM variance computed from the elevation | |
| | GLCM_E_homogeneity | GLCM homogeneity computed from the elevation | |
| | GLCM_E_contrast | GLCM contrast computed from the elevation | |
| | GLCM_E_dissimilarity | GLCM dissimilarity computed from the elevation | |
| | GLCM_E_entropy | GLCM entropy computed from the elevation | |
| | GLCM_E sm | GLCM second moment (angular second moment) computed from the elevation | |
| | GLCM_E_correlation | GLCM correlation computed from the elevation | |
| Terra | slope | Landform slope derived from DTM | Hijmans et al. (2022) |
| | aspect | Slope direction | |
| | roughness | Local surface variability | |
| | flowdir | Direction of the greatest drop in DTM | |
| | moran | Spatial Autocorrelation based on DTM | MORAN (1950) |
| RichDEM | planform | Second derivative of the elevation surface (perpendicular to the direction of the maximum slope) | (Zevenbergen and Thorne, 1987; Barnes, 2016) |
| | profile | Second derivative of the elevation surface (direction of the maximum slope) | (Zevenbergen and Thorne, 1987; Barnes, 2016) |
| | total | Sigma of the profile and planform curvatures | (Zevenbergen and Thorne, 1987; Barnes, 2016) |
| | Bolstad Curvature | Variants of the surface curvature (concavity/convexity) index | (Bolstad and Lillesand, 1992; Barnes, 2016) |
| | McNab Curvature | Variants of the surface curvature (concavity/convexity) index | (McNab, 1989; Barnes, 2016) |

### Appendix D. Global and NIR-based folds for cross-validation

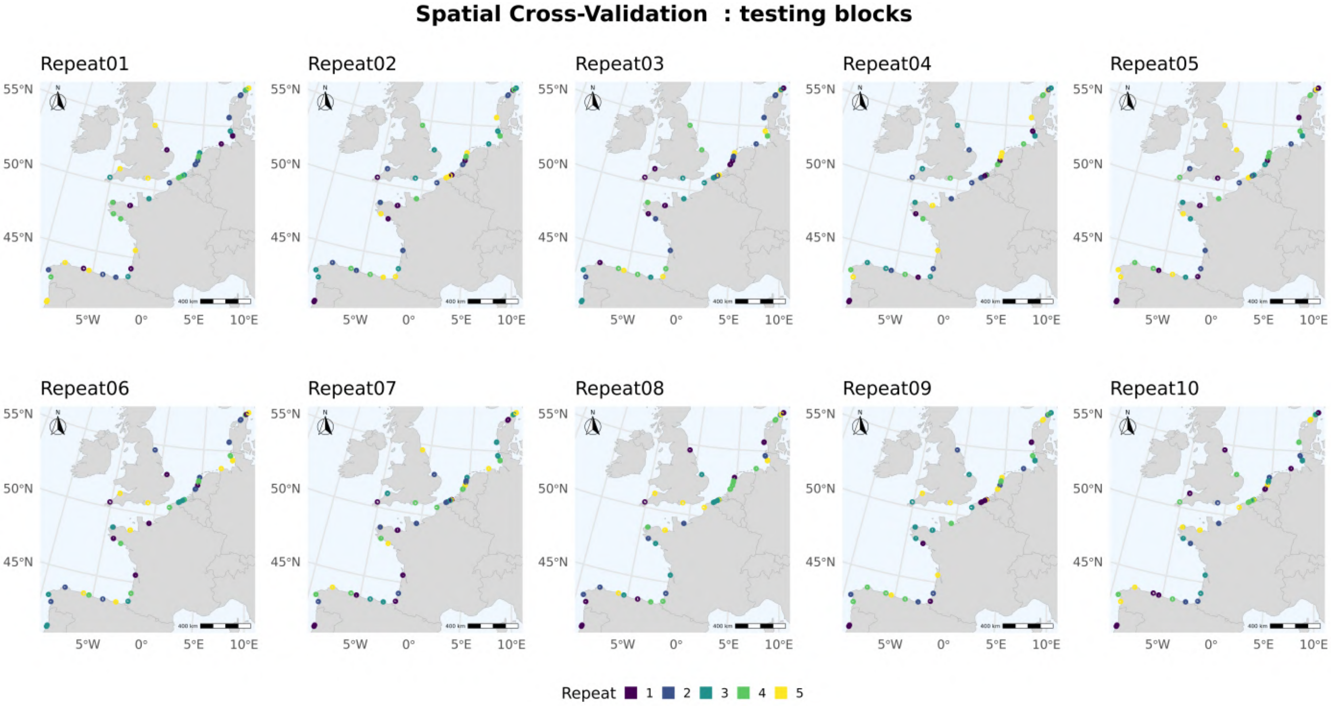

Figure D.1: 25-km block 5-fold cross-validation approach was employed, where each group (1–5) was used once as the testing fold while the remaining groups served as the training set. Each sub-figure illustrates one repetition.

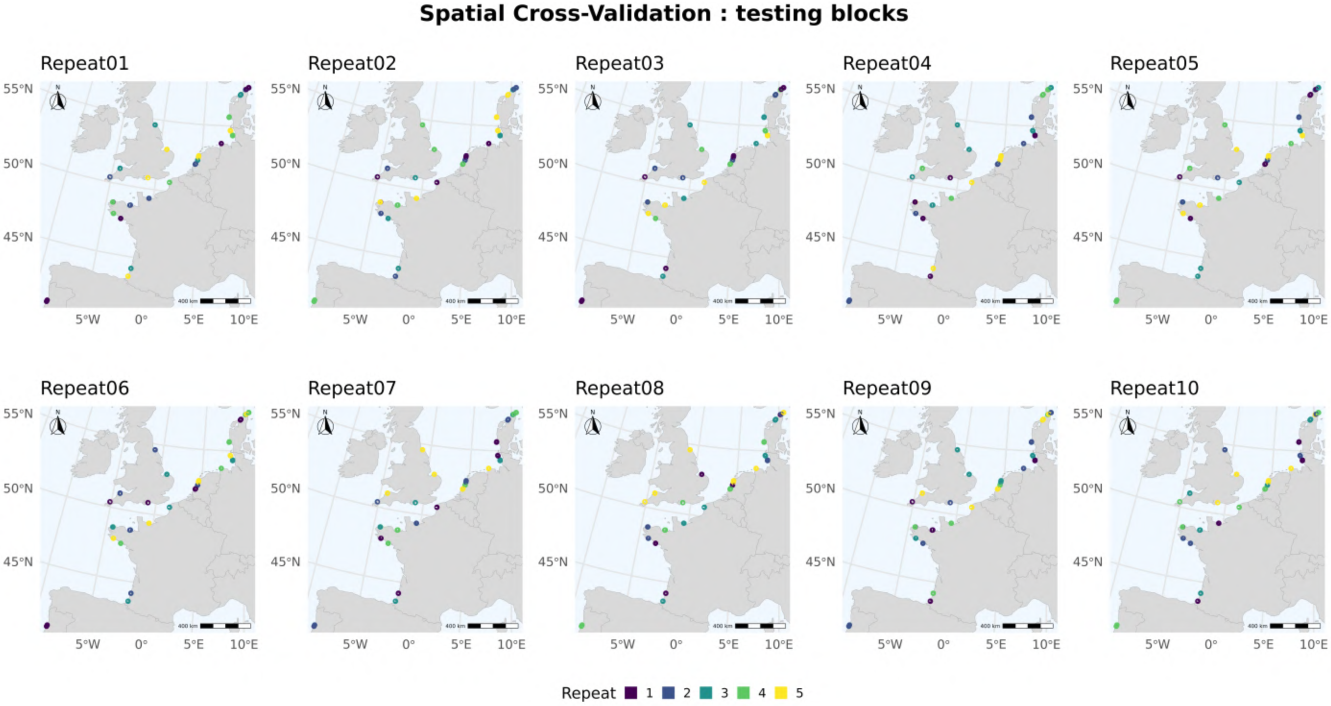

Figure D.2: Only on site with NIR-bands availability: 25-km block 5-fold cross-validation approach was employed, where each group (1–5) was used once as the testing fold while the remaining groups served as the training set. Each sub-figure illustrates one repetition.

### Appendix E. Ground truth sites - illustration

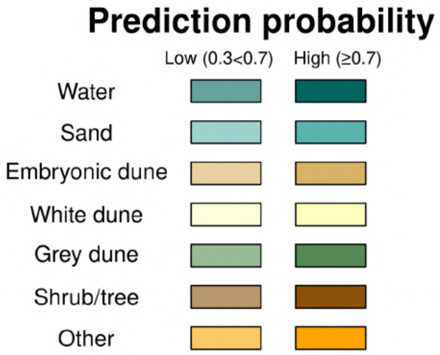

Figure E.1: Common legend for the following figures. The colouring system employed is as follows: - The colouring is based on the predicted class, - A lighter colour is used for a low predicted probability of the class.

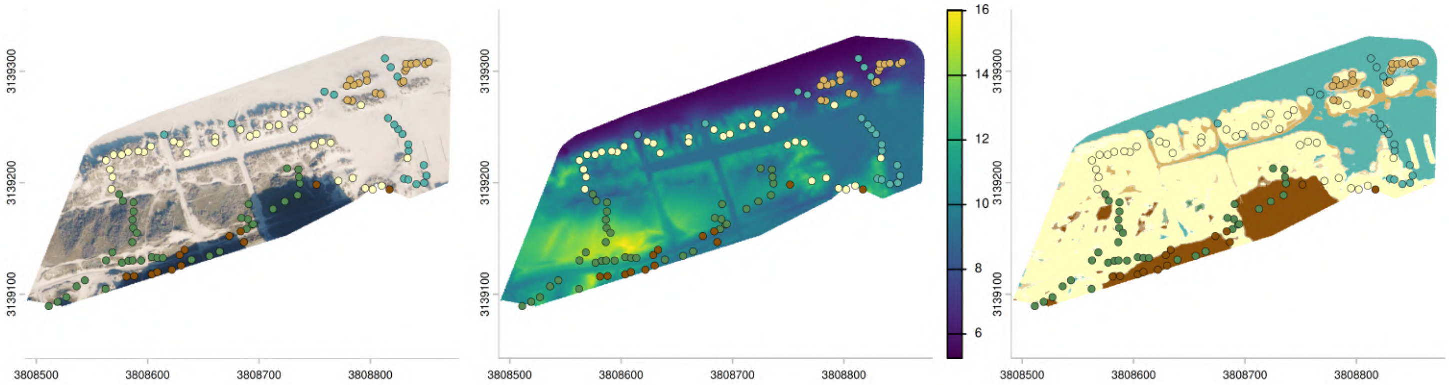

Figure E.2: Belgium, Site De Panne : Aerial orthophoto -left panel- (RGB, resolution 15 cm, captured in February 2025), Elevation -middle panel- (resolution 0.25, captured in October 2024), and predicted probability map using the *selected model* - right panel-. The points on each panel are field-based GCP at the time of the site visit in February 2026. Figure E.1 illustrate the class legend.

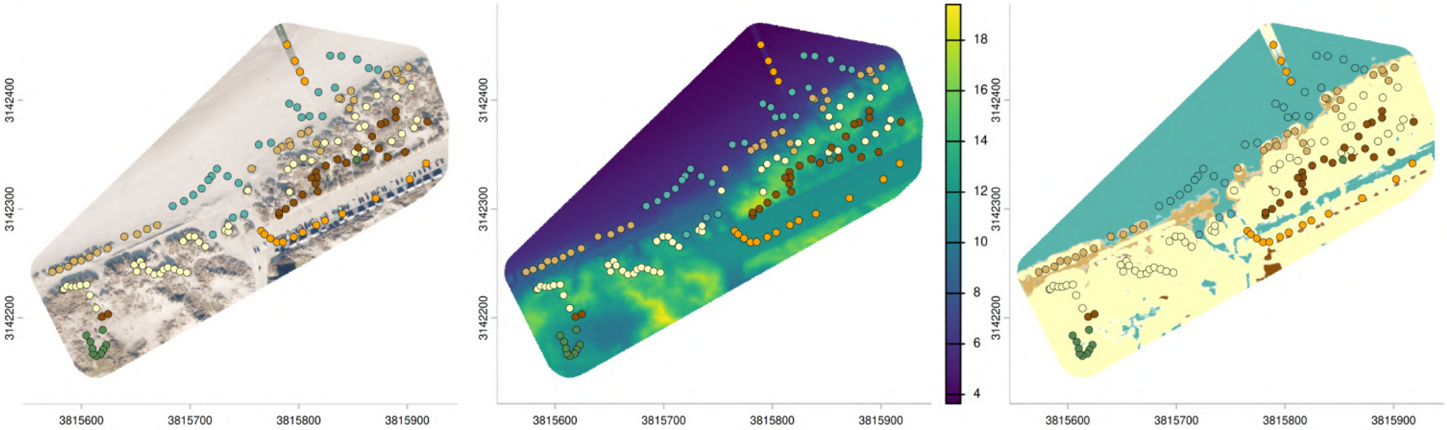

Figure E.3: Belgium, Site New Port : Aerial orthophoto -left panel- (RGB, resolution 15 cm, captured in February 2025), Elevation -middle panel- (resolution 0.25, captured in October 2024), and predicted probability map using the *selected model* - right panel-. The points on each panel are field-based GCP at the time of the site visit in February 2026. Figure E.1 illustrate the class legend.

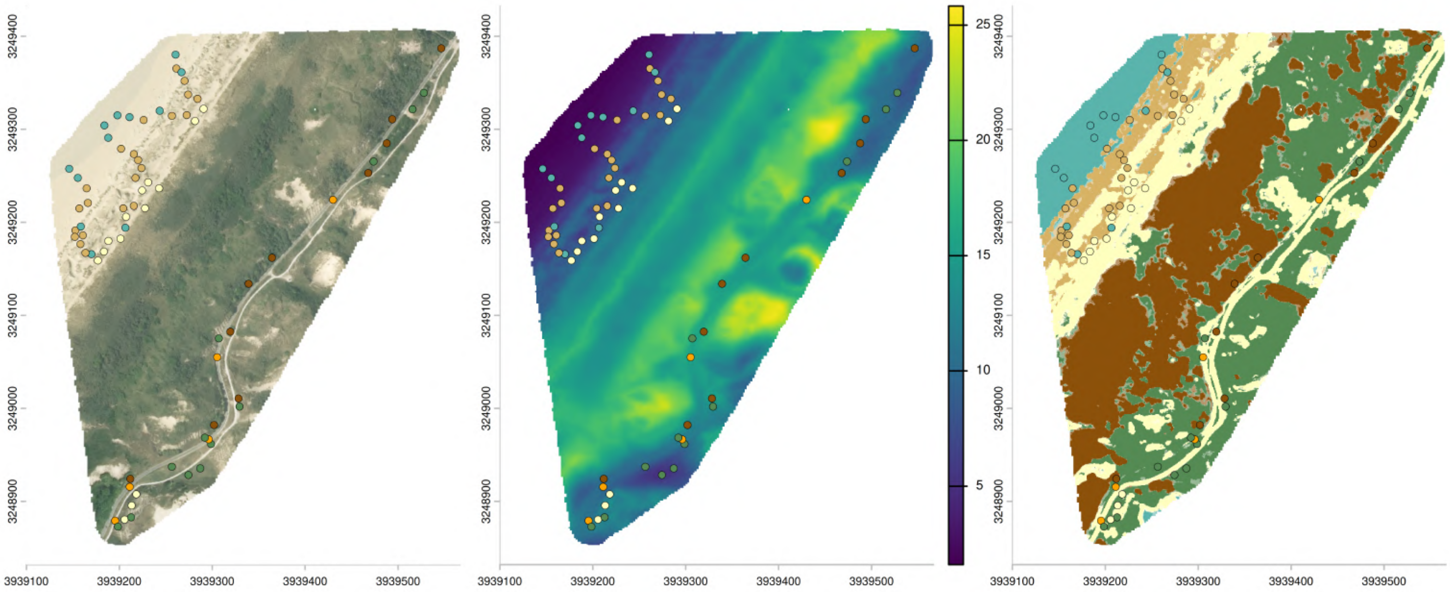

Figure E.4: The Netherlands, Site Katwijk North : Aerial orthophoto -left panel- (RGB + NIR, resolution 25 cm, captured in summer 2025), Elevation -middle panel- (resolution 2m, captured in 2025), and predicted probability map using the *selected model NIR* - right panel-. The points on each panel are field-based GCP at the time of the site visit in November 2025. Figure E.1 illustrate the class legend.

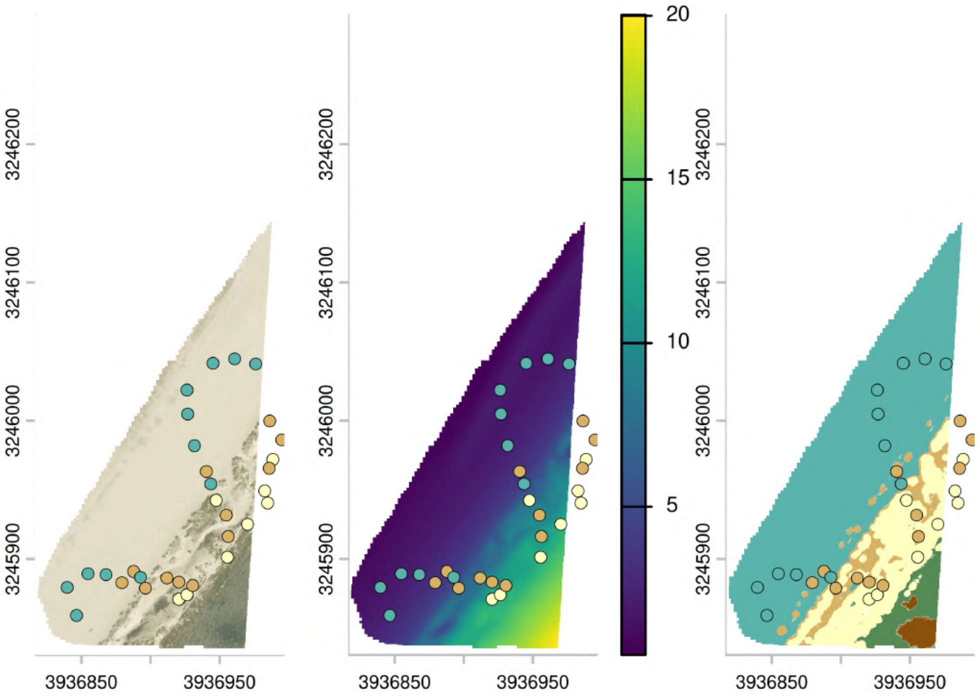

Figure E.5: The Netherlands, Site Katwijk South 1 : Aerial orthophoto -left panel- (RGB + NIR, resolution 25 cm, captured in summer 2025), Elevation -middle panel- (resolution 2m, captured in 2025), and predicted probability map using the *selected model NIR* - right panel-. The points on each panel are field-based GCP at the time of the site visit in November 2025. Figure E.1 illustrate the class legend.

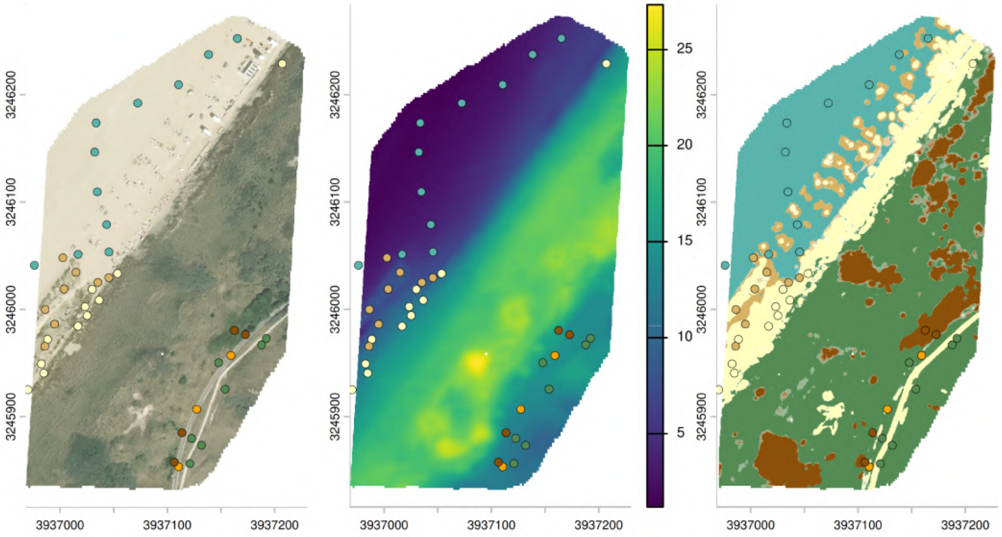

Figure E.6: The Netherlands, Site Katwijk South 2 : Aerial orthophoto -left panel- (RGB + NIR, resolution 25 cm, captured in summer 2025), Elevation -middle panel- (resolution 2m, captured in 2025), and predicted probability map using the *selected model NIR* - right panel-. The points on each panel are field-based GCP at the time of the site visit in November 2025. Figure E.1 illustrate the class legend.

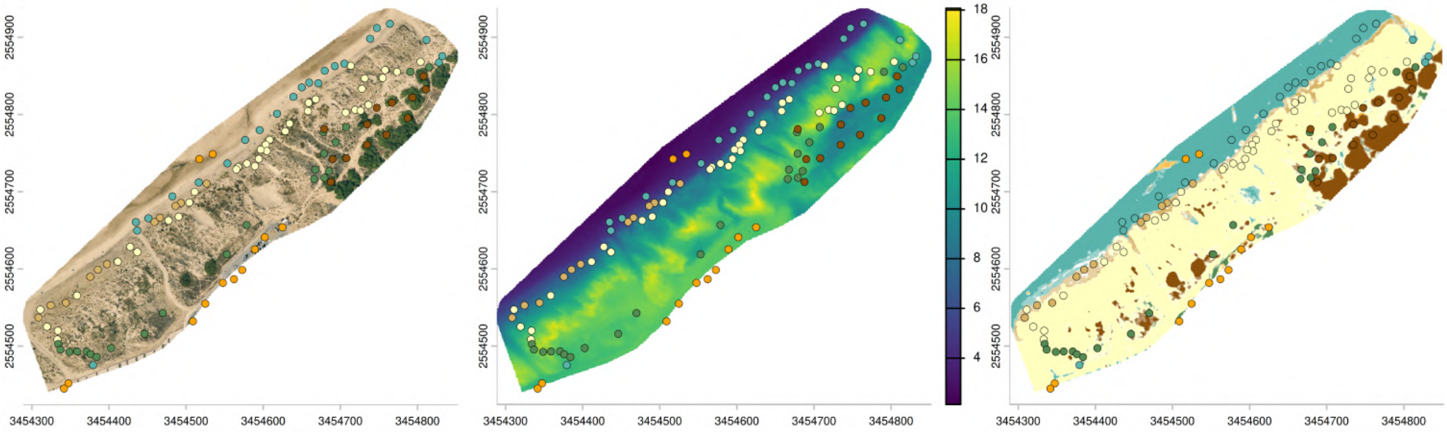

Figure E.7: France, Site Soulac-sur-Mer : Aerial orthophoto -left panel- (RGB, resolution 10 cm, captured in September 2023), Elevation -middle panel- (resolution 1m, captured in September 2023), and predicted probability map using the *selected model* - right panel-. The points on each panel are field-based GCP at the time of the site visit in May 2026. Figure E.1 illustrate the class legend.

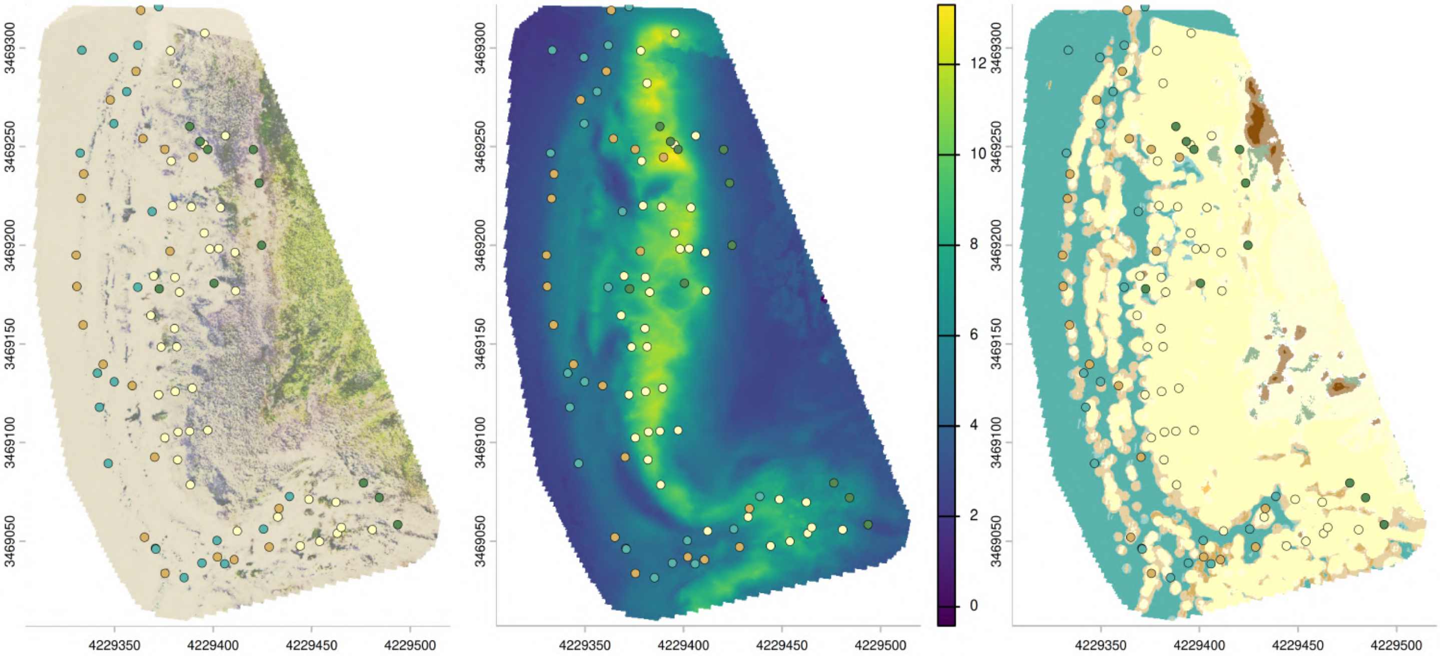

Figure E.8: Germany, Site Santk Peter-Ording : Aircraft orthophoto -left panel- (RGB + NIR, resolution 8 cm, captured in September 2025), Elevation -middle panel- (resolution 8 cm, captured in September 2025), and predicted probability map using the *selected model NIR* - right panel-. The points on each panel are field-based GCP at the time of the site visit in March 2026. Figure E.1 illustrate the class legend.

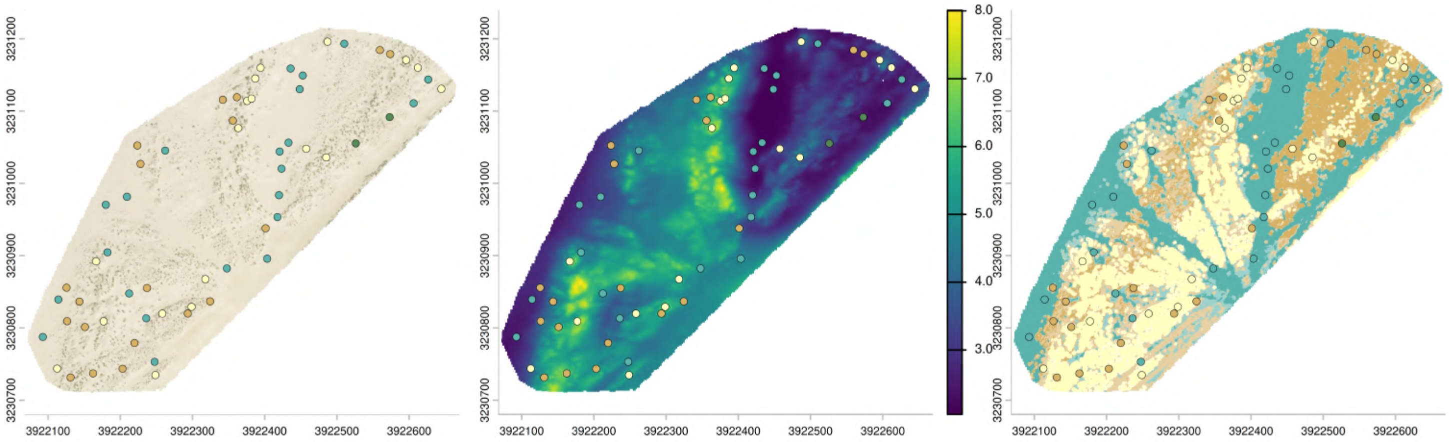

Figure E.9: The Netherlands, Site Zand Motor : Aerial orthophoto -left panel- (RGB + NIR, resolution 25 cm, captured in Summer 2025), Elevation -middle panel- (resolution 50 cm, captured in Summer 2025), and predicted probability map using the *selected model NIR* - right panel-. The points on each panel are field-based GCP at the time of the site visit in February 2026. Figure E.1 illustrate the class legend.

### Appendix F. Variable selection for NIR-derived variables

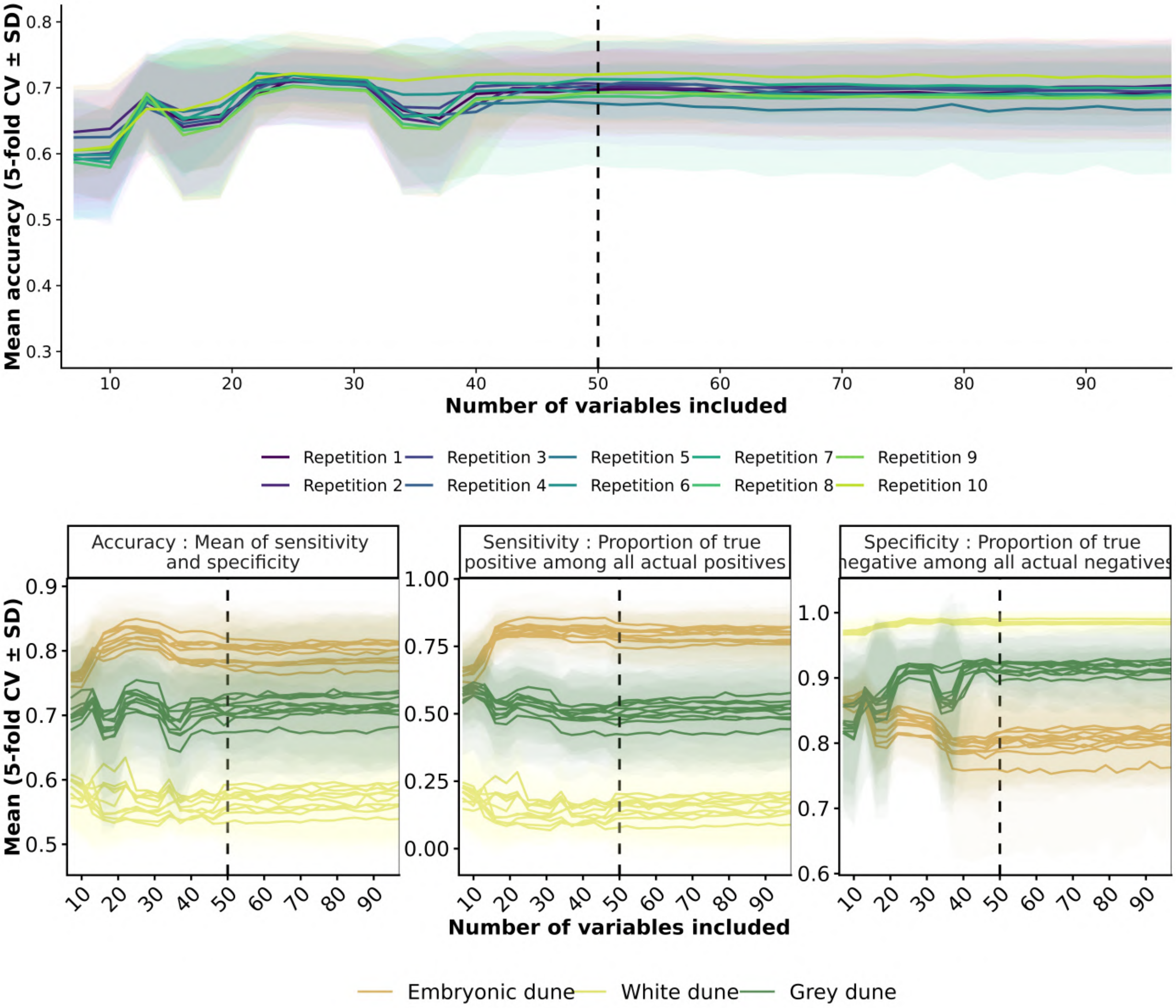

Figure F.1: Mean overall accuracy and class-specific metrics calculated based on the number of variables included in the model. The vertical dotted line indicates the number of variables (50) included in the *Selected model based on NIR-derived variables*, detailed with variable names and order as shown in Figure F.2.

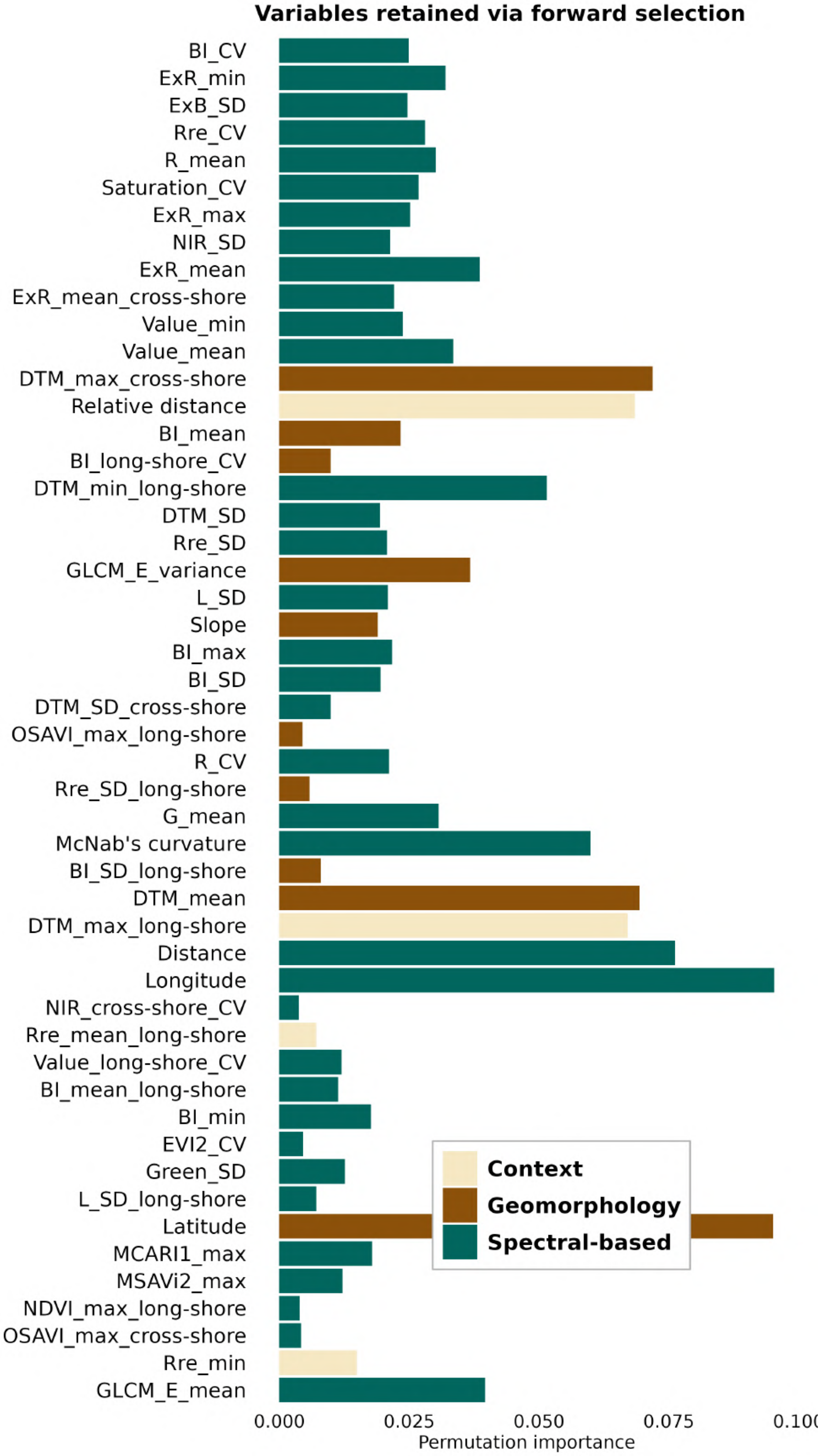

Figure F.2: Variables selected in the *Selected model based on NIR-derived variables* by forward selection methods on 5-folds x 5 repetitions ordered by the higher retained frequency. X-axis presents the variables relative contribution obtain by permutation importance calculated on the full dataset permutation variable importance measure, by its definition, reflects the improvement in predictive ability if a variable is used for making the prediction.

### Appendix G. Model metrics depend on the region

Table G.1: Classification metrics with mean (SD) in percentage by geographical group. The mean and standard deviation are calculated across the 10 repetitions. *WD* = White dune, *ED* = Embryonic dune, *GD* = Grey dune. Zone 1 = France except the north, Zone 2 = North of France, Belgium and The Netherlands, Zone 3 = Germany and Denmark, Zone 4 = Portugal and Spain, Zone 5 = UK and Ireland

| Metric | Zone 1 | Zone 2 | Zone 3 | Zone 4 | Zone 5 |
| --- | --- | --- | --- | --- | --- |
| **Accuracy** | 76.04 (1.31) | 78.44 (1.25) | 62.94 (7.39) | 63.33 (2.22) | 56.28 (4.13) |
| **F1 Score *ED*** | 24.27 (8.32) | 46.15 (6.86) | 5.94 (4.66) | 21.6 (4.35) | 7.02 (4.25) |
| **F1 Score *GD*** | 67.85 (1.9) | 69.34 (2.2) | 13.04 (8.78) | 61.37 (3.1) | 2.87 (4.66) |
| **F1 Score *WD*** | 72.02 (3) | 74.97 (1.47) | 75.44 (3.22) | 36.34 (6.15) | 74.43 (5.17) |
| **Specificity *ED*** | 96.42 (0.27) | 95.69 (0.42) | 94.57 (0.29) | 86.65 (0.66) | 97.21 (0.12) |
| **Specificity *GD*** | 91.37 (0.46) | 93.62 (0.45) | 91.27 (1.05) | 89.43 (1.51) | 90.14 (0.66) |
| **Specificity *WD*** | 92.53 (1.39) | 94.67 (0.47) | 96.39 (0.93) | 85.36 (1.75) | 67.12 (4.51) |
| **Sensitivity *ED*** | 43.01 (14) | 59.14 (8.28) | 21.34 (6.75) | 60.78 (14.09) | 11.85 (6.52) |
| **Sensitivity *GD*** | 75.92 (3.8) | 78.89 (1.93) | 15.4 (18.08) | 56.56 (3.5) | 2.88 (3.9) |
| **Sensitivity *WD*** | 69.63 (1.65) | 65.77 (1.74) | 63.57 (4.87) | 33.67 (4.7) | 85.83 (2.13) |
| **Precision *ED*** | 17.21 (6.63) | 37.91 (6.07) | 4.36 (4.86) | 13.22 (2.84) | 5.2 (3.23) |
| **Precision *GD*** | 61.44 (2.32) | 61.9 (2.92) | 14.88 (5.24) | 67.36 (5.11) | 3.15 (6.02) |
| **Precision *WD*** | 74.68 (5.04) | 87.2 (1.06) | 93.13 (1.63) | 39.64 (8.21) | 65.89 (6.93) |

Table G.2: Classification metrics with mean (SD) in percentage by geographical group for NIR-based model. The mean and standard deviation are calculated across the 10 repetitions. *WD* = White dune, *ED* = Embryonic dune, *GD* = Grey dune. Zone 1 = France except the north, Zone 2 = North of France, Belgium and The Netherlands, Zone 3 = Germany and Denmark, Zone 4 = Portugal and Spain, Zone 5 = UK and Ireland

| Metric | Zone 1 | Zone 2 | Zone 3 | Zone 4 | Zone 5 |
| --- | --- | --- | --- | --- | --- |
| **Accuracy** | 74.35 (2.79) | 71.97 (1.01) | 75.61 (1.69) | 45.48 (7.36) | 67.45 (5.65) |
| **F1 Score *ED*** | 6.86 (7.5) | 22.52 (2.87) | 12.48 (1.72) | 1.2 (0.96) | 14.48 (3.48) |
| **F1 Score *GD*** | 71.91 (2.53) | 65.93 (1.43) | 29.98 (12.5) | 15.08 (11) | 11.71 (6.09) |
| **F1 Score *WD*** | 58.74 (8.07) | 68.33 (1.56) | 76.82 (2.28) | 10.53 (2.93) | 79.41 (6.3) |
| **Specificity *ED*** | 95.64 (0.31) | 94.17 (0.18) | 95.37 (0.05) | 62.45 (0.31) | 97.38 (0.06) |
| **Specificity *GD*** | 90.22 (1.22) | 89.91 (0.52) | 94.22 (1.08) | 99.07 (0.68) | 88.8 (0.8) |
| **Specificity *WD*** | 90.6 (2.28) | 91.08 (1.72) | 95.78 (1.17) | 83.21 (3.89) | 74.58 (6.32) |
| **Sensitivity *ED*** | 4.38 (10.28) | 30.12 (2) | 70.16 (4.67) | 83.65 (12.46) | 78.47 (13) |
| **Sensitivity *GD*** | 76.35 (4.14) | 76.47 (2.09) | 29.74 (12.25) | 8.95 (7.05) | 10.22 (5.08) |
| **Sensitivity *WD*** | 61.51 (5.82) | 58.19 (0.93) | 67.53 (3.24) | 7.38 (1.92) | 84.54 (1.98) |
| **Precision *ED*** | 1.35 (3.17) | 18.17 (3.1) | 6.86 (1.01) | 0.61 (0.49) | 8.07 (2.16) |
| **Precision *GD*** | 68.24 (4.59) | 58.06 (2.71) | 30.84 (13.62) | 58.21 (31.04) | 13.91 (7.88) |
| **Precision *WD*** | 57.19 (11.87) | 82.81 (3.55) | 89.27 (3.3) | 19.48 (7.89) | 75.24 (9.18) |
